# Beyond database size: chemical coverage and diversity of tandem mass spectrometry databases for metabolomics

**DOI:** 10.64898/2026.12.05.771150

**Authors:** Roger Giné, Clément Frainay, Jordi Capellades, Federico I. Brigante, Victoria Deleray, Jasmine Zemlin, Bashir Mayahi, Maria Vinaixa, Corinna Brungs, Steffen Neumann, Tytus Mak, Emma L. Schymanski, Pieter C. Dorrestein, Tomáš Pluskal, Fabien Jourdan, Oscar Yanes

## Abstract

The structural characterization of small molecules remains a major challenge in metabolomics, where tandem mass spectrometry (MS/MS) and the comparison of characteristic fragmentation patterns against reference spectral libraries play a central role in metabolite identification. Over the past decade, spectral resources have expanded substantially, but their chemical coverage, complementarity and diversity have yet to be studied in detail. Here, we present an integrated quantitative and qualitative assessment of 13 MS/MS spectral resources, encompassing community repositories (GNPS, MassBank, MoNA, MS-DIAL and HMDB), open spectral library initiatives (Enveda, MS^n^Lib and GNPS Synthesis), commercial resources (METLIN, NIST23/26 and mzCloud), and collections developed to support machine learning applications (MassSpecGym, NPLIB1 and Spectraverse). Collectively, these resources contain 569,473 unique small molecules associated with 9.94 million tandem mass spectra. We assessed their coverage of seven major structural reference databases—HMDB, LIPID MAPS, ChEBI, LOTUS, COCONUT, PubChemLite and NORMAN SusDat—which collectively catalogue more than 1.1 million unique structures. We also evaluated spectral coverage of genome-scale metabolic reconstructions from five model organisms: *Mus musculus*, *Homo sapiens*, *Escherichia coli*, *Saccharomyces cerevisiae* and *Arabidopsis thaliana*, identifying metabolic pathways and metabolites that remain underrepresented in current spectral resources. Chemical diversity was characterized using chemical ontology, molecular scaffolds, and molecular fingerprints, revealing substantial differences in chemical space coverage that were not necessarily associated with database size. Furthermore, analysis of fragment ion richness and recurrence revealed skewed frequency distributions across spectral resources, with the 1,000 most frequent fragment ions accounting for approximately 45–65% of all observations. Notably, greater structural diversity did not necessarily translate into a less concentrated distribution of fragment ion occurrences. Together, these analyses provide an updated overview of the MS/MS spectral landscape, highlighting substantial gaps between catalogued chemical space and experimental spectral coverage, as well as the complementary nature of structural and spectral diversity. Our findings offer a framework for selecting and integrating spectral resources, prioritizing future experimental spectral acquisition, and developing more representative training datasets and generalizable computational approaches for metabolite and small molecule annotation.

## Introduction

Advances in tandem mass spectrometry (MS/MS) instrumentation and acquisition strategies, including data-dependent acquisition (DDA)^1^, data-independent acquisition (DIA)^2^ and targeted MS/MS approaches^3^, have substantially increased the capacity to acquire informative fragmentation spectra across a broad range of metabolites. As a result, MS/MS has become a cornerstone of metabolomics, enabling the structural characterization and annotation of small molecules through their characteristic fragmentation patterns^4^.

Spectral reference libraries enable the comparison of experimental spectra with previously acquired reference data, thereby supporting metabolite annotation and identification, provided that additional orthogonal properties are also consistent^5^. Over the past decade, several spectral databases and community-driven initiatives have been established to collect, curate and disseminate MS/MS data. These resources differ in their scope, data acquisition strategies, annotation standards, fragmentation coverage and accessibility. General-purpose repositories, such as MassBank^6,7^, the Global Natural Products Social Molecular Networking (GNPS) platform^8^ and the MassBank of North America (MoNA)^9^, coexist with proprietary or commercial resources, such as mzCloud, NIST^10^ and METLIN^11,12^, providing complementary collections of reference spectra. More recently, new resources have emerged with a stronger focus on computational applications, including MassSpecGym^13^ and Spectraverse^14^, which provide spectral data collections designed and curated to support the development and benchmarking of machine-learning approaches in mass spectrometry. In parallel, open spectral resources such as Enveda-180 (Enveda Biosciences)^15^ and MS^n^Lib^16^ have expanded the available chemical space by incorporating substantial collections of spectra from synthetically generated compounds, including those produced through combinatorial chemistry. Together, these developments reflect the increasing diversification of spectral resources, not only in terms of their chemical coverage and data generation strategies, but also in their intended applications. Their integration has further enabled large-scale spectral matching and repository-scale molecular networking approaches^17^, expanding the possibilities for metabolite annotation and chemical-space exploration^18^.

The development of these resources has substantially changed the landscape of spectral data availability since the first comprehensive assessment of mass spectral databases in metabolomics, published a decade ago^19^. Nevertheless, the increasing number and diversity of spectral resources raise important questions that extend beyond database availability and size. In particular, the extent to which these collections overlap, contribute complementary chemical information and represent the chemical space relevant to biological, biomedical and environmental systems remains insufficiently characterized, despite more recent efforts to discuss their role in computational metabolomics^20^. Differences in compound representation, spectral acquisition strategies and metadata may also influence their suitability for metabolite identification across different chemical classes and biological contexts. Furthermore, the relationship between spectral resources and existing structural databases, as well as the representation of metabolites included in genome-scale metabolic reconstructions, has not been systematically reassessed in almost a decade^21^.

Here, we provide an updated assessment of ESI-MS/MS spectral databases encompassing open, freely downloadable repositories and restricted-access resources, including commercial libraries, moving beyond a descriptive inventory to quantitatively characterize their content, chemical coverage and complementarity. We first examine their distribution of MS^n^ stages, compound uniqueness, precursor ion species and spectral depth, and then investigate their overlap with major structural databases used in metabolomics to assess the extent to which existing spectral resources represent the known chemical space. We further evaluate their coverage of metabolites included in genome-scale metabolic reconstructions of representative model organisms, identifying metabolic pathways and compound classes that remain underrepresented. We then characterize the chemical diversity of these spectral collections based on chemical ontology, molecular scaffolds and molecular fingerprints. Finally, we examine fragment ion richness and recurrence to assess the extent to which structural diversity translates into a diverse repertoire of experimentally observed fragmentation signals.

## Results

### 1. Characterization of MS/MS spectral databases

We surveyed 13 spectral databases relevant to metabolomics, including general purpose community repositories (GNPS, MS-DIAL, MassBank, MoNA, and HMDB), open spectral library initiatives (Enveda, MS^n^Lib, GNPS Synthesis), commercial resources (Agilent-METLIN, NIST23 and NIST26, and mzCloud), and databases designed and curated to support machine-learning applications (MassSpecGym, NPLIB1, and Spectraverse).

The analysis was restricted to tandem mass spectra acquired using collision-induced dissociation (CID) or higher-energy collisional dissociation (HCD), irrespective of analyzer type (quadrupole time-of-flight, or Orbitrap) or ionization polarity. Using spectral metadata and chemical identifiers, we characterized four complementary aspects of these resources: fragmentation depth, compound uniqueness across databases, precursor ion adduct distributions, and the number of spectra available per structure (Figure 1).

**Figure 1.**
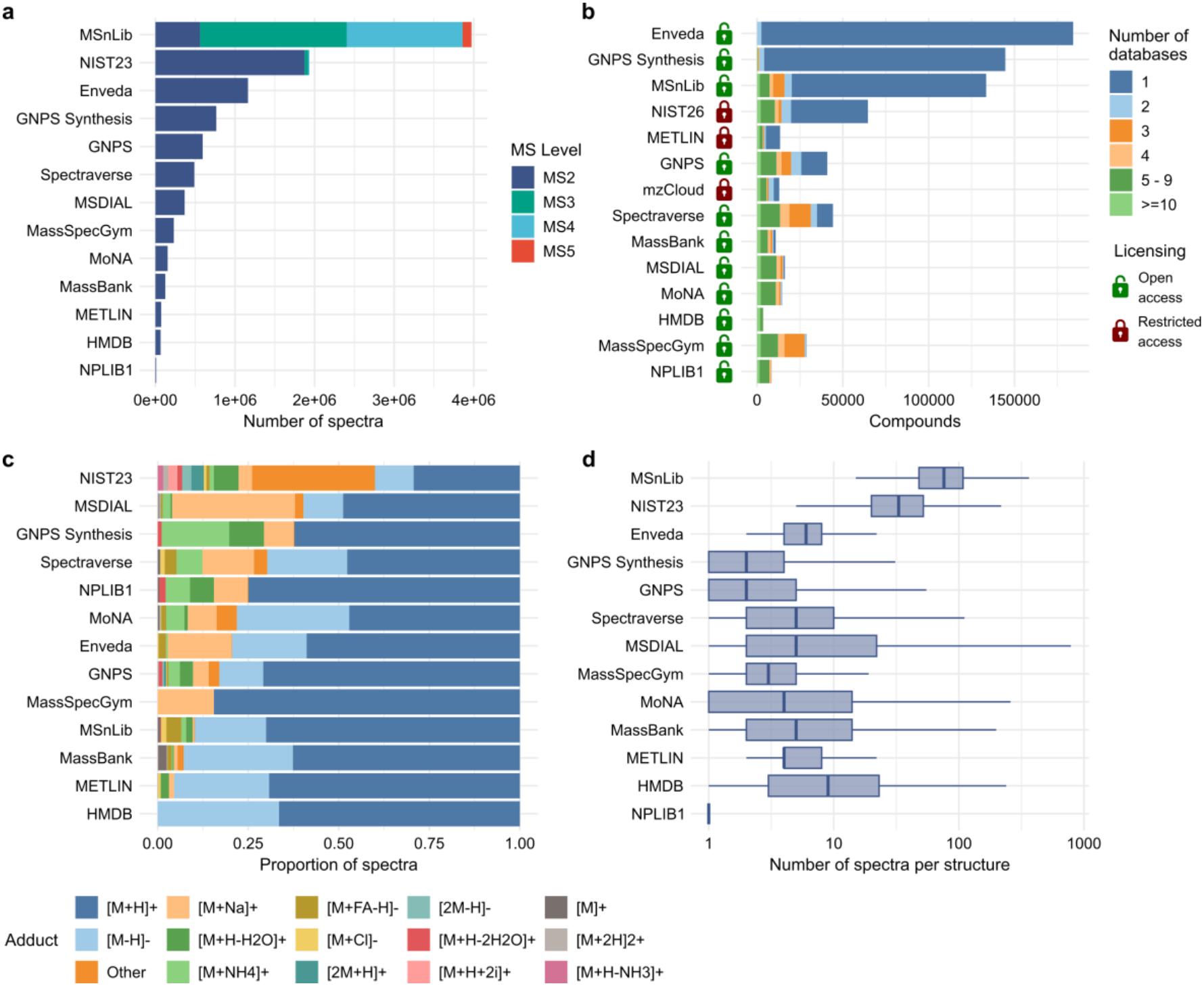
Comparative characterization of ESI-MS/MS spectral databases. **a)** Number of spectra classified by MS fragmentation stage, from MS2 to MS5. **b)** Number of compounds in each database, stratified by the number of databases in which the corresponding 14-character InChIKey was identified. Databases are ordered by decreasing uniqueness, defined as the fraction of compounds found exclusively in each database. **c)** Relative distribution of precursor ion adducts and related ion species across databases. The Other category comprises 27,424 distinct labels, most of which are associated with in-source fragmentation and are found exclusively in the NIST23 database. Databases are ordered by increasing proportion of protonated and deprotonated molecules ([M+H]⁺ and [M−H]⁻, respectively). **d)** Distribution of the number of spectra available per structure, shown on a logarithmic horizontal axis. The analysis was restricted to spectra acquired using CID or HCD. Since only structural information (InChIKeys) was available for NIST26, it was included in the compound level analysis but not spectral analysis. Given the substantial structural overlap between NIST23 and NIST26, spectral data from NIST23 were used as a representative baseline for the spectral level analyses (a, c and d), rather than excluding NIST from these comparisons. Database releases and inclusion criteria are described in the Methods.

#### Distribution of MS^n^ stages

Most databases consisted predominantly of MS2 spectra, whereas MS^n^Lib and NIST23 provided higher order fragmentation coverage (Figure 1a). MS^n^Lib showed the largest representation of multistage fragmentation, with spectra extending through MS5. Its higher order spectra constitute a unique resource for investigating sequential fragmentation pathways and evaluating computational approaches that exploit multistage MS data. Importantly, MS3 and higher order spectra may also help discriminate structural isomers whose MS2 spectra exhibit high cosine similarity, provided that the relevant multistage fragmentation data are available. By contrast, the remaining databases were mostly restricted to MS2.

#### Compound uniqueness and overlap

We assessed database overlap by determining the number of databases in which each compound (defined by the 14-character InChIKey skeleton block) was represented (Figure 1b). Enveda and GNPS Synthesis (see Methods for spectral database preprocessing) exhibited the greatest compound uniqueness, both in absolute and relative terms. MS^n^Lib and NIST26 also contained large proportions of unique compounds, although both shared compounds with other databases, including a subset represented in five or more resources. In contrast, community-contributed repositories, including MoNA, MassBank, GNPS, and HMDB, as well as compiled resources such as Spectraverse, MassSpecGym, and NPLIB1, showed comparatively limited contributions of unique compounds. This pattern is consistent with overlapping deposition practices by users and, for compiled resources, the reuse of spectra or structures from existing libraries.

#### Distribution of precursor ion species

Protonated and deprotonated molecules, [M+H]⁺ and [M−H]⁻, respectively, were the predominant precursor ion species across the analyzed databases (Figure 1c). Together, these two ion types accounted for more than 75% of the spectra in most resources, highlighting the predominance of conventional protonation and deprotonation in ESI-MS/MS library acquisition. Among alternative precursor ion species, sodium ([M+Na]⁺) and ammonium ([M+NH_4_]⁺) adducts were the most abundant in positive ion mode, whereas chloride ([M+Cl]⁻) and formate ([M+FA−H]⁻) adducts were the most abundant in negative ion mode. Overall, the distributions revealed a bias towards positive ion acquisition, which may partly reflect the chemical composition of spectral libraries. Compounds containing basic nitrogen atoms, particularly N-heterocyclic bases, and neutral scaffolds without readily ionizable acidic groups tend to favor protonation and are therefore more readily detected in positive ion mode. In addition to chemical factors, instrumental effects may contribute to the observed imbalance.

NIST23 stood out for its diversity of precursor ion species and related entries classified here as *Other*, which accounted for 33.95% of its MS/MS spectra, approximately six times the corresponding proportion in the next database, MoNA (5.6%). More than 27,000 distinct in-source fragments (ISFs) used as MS/MS precursors dominated this category^22^. Additional precursor ion species included dimeric ions, such as [2M+H]⁺ and [2M−H]⁻, as well as ions associated with neutral losses, including water and ammonia. The representation of these less common species is potentially valuable for compound identification but also introduces heterogeneity that should be considered when comparing databases or developing computational workflows.

#### Spectral coverage depth

Finally, we quantified the number of spectra associated with each structure as a measure of spectral coverage depth (Figure 1d). Multiple spectra for the same compound can capture complementary fragmentation behavior arising from different precursor ion species, collision energy settings, and fragmentation stages. Most databases had median coverage depths of 2–9 spectra per compound. MS^n^Lib and NIST23 were clear exceptions, with median values of 76 and 33 spectra per compound, respectively. Despite their similarly high spectral depths, these two libraries achieved this through different acquisition strategies. MS^n^Lib’s high spectral depth reflects its extensive MS3–MS5 coverage, whereas NIST23 achieves comparable depth primarily through MS2 spectra acquired across multiple collision energies (mean number of collision energies per compound is 11.7), including those of in-source fragments and less common adducts.

### 2. Coverage of structural databases by spectral data

To assess how current spectral databases represent the chemical space compiled in structural databases, we first selected seven structural databases used in metabolomics and adjacent application domains. These included databases focused on human and other living organisms (HMDB, LIPID MAPS, and ChEBI), natural products (LOTUS and COCONUT), and environmental chemicals and exposome research (PubChemLite and NORMAN SusDat) (see Methods for version details). Generalist chemical databases, such as PubChem and ChemSpider, were excluded because they contain vast numbers of synthetic compounds without documented occurrence in biological or environmental samples, the primary focus of metabolomics studies.

We first characterized the overlap between these structural databases using the first 14 characters of the InChIKey as a structure identifier (Supplementary Figure 1a). A total of 1,164,648 unique structures were found. Although databases covering related domains showed some degree of overlap, the largest intersections in the UpSet plot corresponded to database-specific structures, with 385,743 compounds found exclusively in PubChemLite and 257,193 exclusively in COCONUT. This highlights the complementarity of structural databases, each contributing substantial unique chemical space. Nevertheless, a non-negligible proportion (27%) of compounds was shared between structural databases. For example, the LOTUS–COCONUT intersection comprised 91,433 structures, consistent with their overlapping focus on natural products. Similarly, NORMAN SusDat shared a large number of compounds with PubChemLite, reflecting their common focus on environmental chemicals and contaminants. Intersections involving three or more databases are also substantial (Supplementary Figure 1b). All LOTUS structures are represented in COCONUT. The overlap between LIPID MAPS and HMDB was more limited than might be expected given their shared relevance to metabolomics and lipidomics: 11,081 structures, corresponding to 25.18% of LIPID MAPS, were also present in HMDB.

The ClassyFire superclass annotation confirmed these observations, revealing marked differences in chemical ontology composition across structural databases (Supplementary Figure 1c). HMDB and LIPID MAPS were strongly dominated by lipids and lipid-like molecules, whereas the remaining databases exhibited broader and more balanced distributions across multiple superclasses.

We next assessed the coverage of structural databases by spectral databases (Figure 2). Coverage was limited in both directions: spectral databases covered only a small fraction of the chemical space represented in structural databases, while also containing substantial chemical space absent from the selected structural resources. Of the approximately 1.16 million unique structures in the combined structural reference space, only 84,796 were represented in at least one spectral database, corresponding to an overall coverage of 7.3%. To facilitate the identification of unmatched structures, we provide a list with their PubChem compound identifiers (CIDs), chemical ontology annotations and commercial supplier information, where available (see Data Availability).

**Figure 2.**
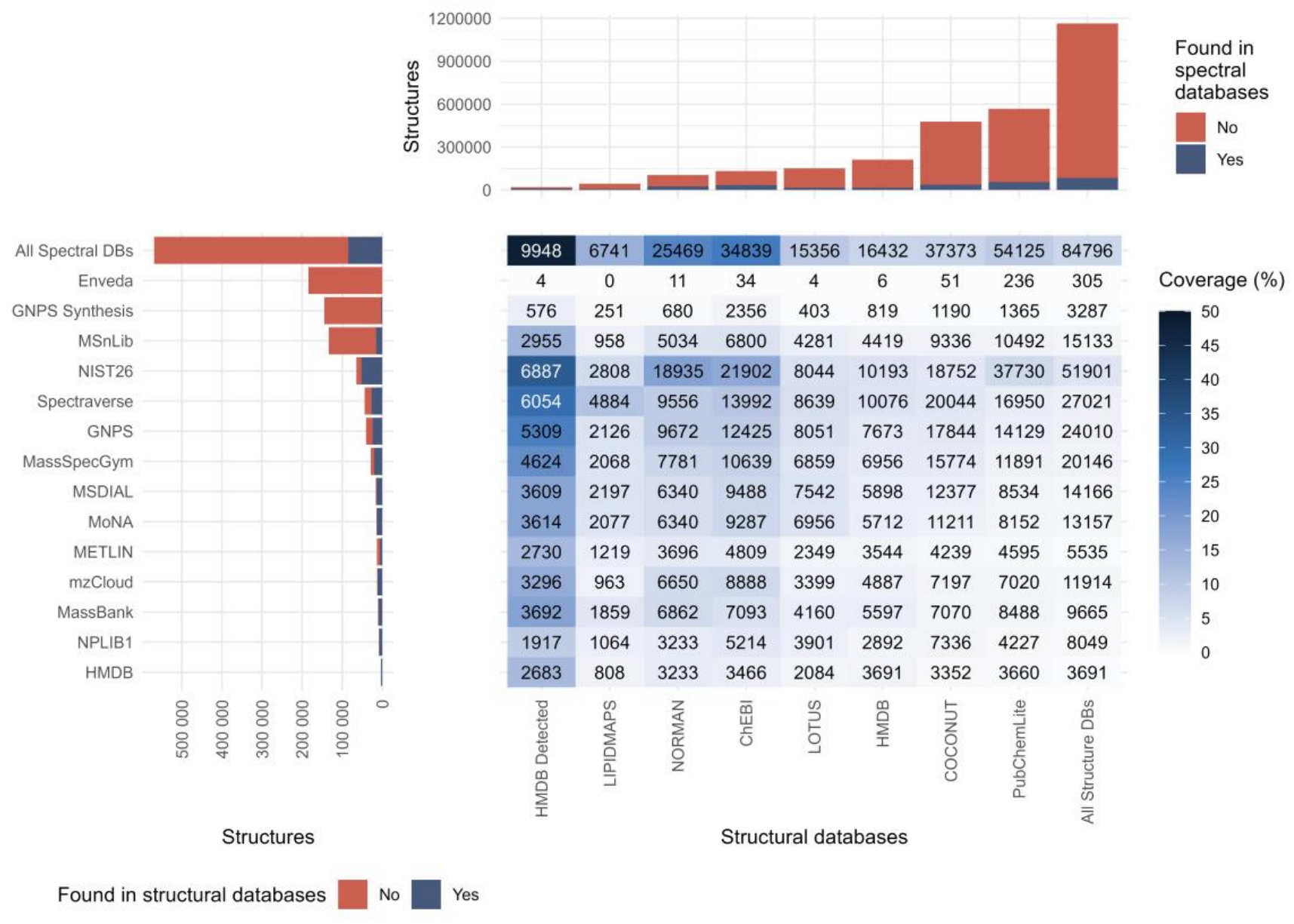
Coverage of structural databases by ESI-MS/MS spectral data. Number of unique structures from each spectral database that could be matched to at least one of the seven structural reference databases (left), and number of structures from each structural database represented in at least one spectral database (top). The rightmost bar indicates the total number of structures in the combined spectral database collection that matched the structural reference union. Heatmap showing the percentage of structures in each structural database (rows) represented in each spectral database (columns). The coverage percentages were calculated relative to the total number of structures of each structural database (i.e. column-wise). The final column indicates the overall coverage achieved by combining all spectral databases. Structure matching was performed using the first 14 characters of the InChIKey.

To keep this resource manageable and prioritize compounds consistently represented across structural databases, the list was restricted to unmatched structures present in more than 50% of the seven structural databases examined, yielding 11,272 compounds (Supplementary File 1).

NIST26 contributed the largest number of structures to this overlap (51,901), followed by Spectraverse and GNPS. In terms of absolute representation, PubChemLite and COCONUT contained the largest numbers of structures matched to spectral data, followed by ChEBI.

Neither the size nor the uniqueness of a spectral database necessarily translates into improved coverage of the chemical space represented in structural databases. This is exemplified by Enveda, GNPS Synthesis and MS^n^Lib, whose collections largely comprise spectra from newly synthesized compounds, particularly those generated through combinatorial chemistry, that are absent from the selected structural databases. Importantly, these resources differ in the rationale underlying their chemical composition. Whereas Enveda primarily comprises synthetic drug-like compounds not specifically designed to reflect naturally occurring chemical diversity^15^, GNPS Synthesis explores biologically plausible chemical transformations of known endogenous and exposure-derived compounds^18^. The latter provides experimental spectra for potential metabolites whose biological occurrence remains unconfirmed, following a rationale similar to that of predicted and expected metabolites in HMDB. By contrast, most of the remaining spectral databases predominantly contain spectra of previously reported compounds represented in structural databases. This is clearly exemplified by the “HMDB Detected” subset, comprising experimentally quantified and non-quantified metabolites, in which the combined spectral databases covered 48.2% of the entries, representing the highest coverage among all structural references. This subset provides a more biologically grounded basis for assessing spectral coverage. In contrast, coverage dropped to only 3.4% when the full HMDB collection, including predicted and expected compounds, was considered. This substantial difference highlights the importance of distinguishing experimentally observed metabolites from computationally predicted or expected compounds when assessing spectral database coverage.

### 3. Coverage of genome-scale metabolic reconstructions by MS/MS spectral databases

To assess the representation of metabolically relevant compounds in MS/MS spectral databases, we evaluated their coverage of genome-scale metabolic reconstructions (GSMRs) for five widely used model organisms: *Mus musculus, Homo sapiens, Escherichia coli, Saccharomyces cerevisiae* and *Arabidopsis thaliana* (Figure 3). Coverage varied across both spectral databases and organisms (Figure 3a). Individual spectral resources showed median coverage below 40%, with particularly low coverage observed for Enveda and GNPS Synthesis, followed by NPLIB and MS^n^Lib. The proportionally higher coverage observed for *A. thaliana* is likely related to the scope of its metabolic reconstruction, which includes only core metabolic reactions. Combining all spectral databases increased coverage across all five organisms by 5-10% (mean 8.19%), reaching 31% for *M. musculus* and 40% for *H. sapiens*, 46% for *E. coli*, 45% for *S. cerevisiae* and 66% for *A. thaliana*, relative to the total number of compounds in these GSMRs.

**Figure 3.**
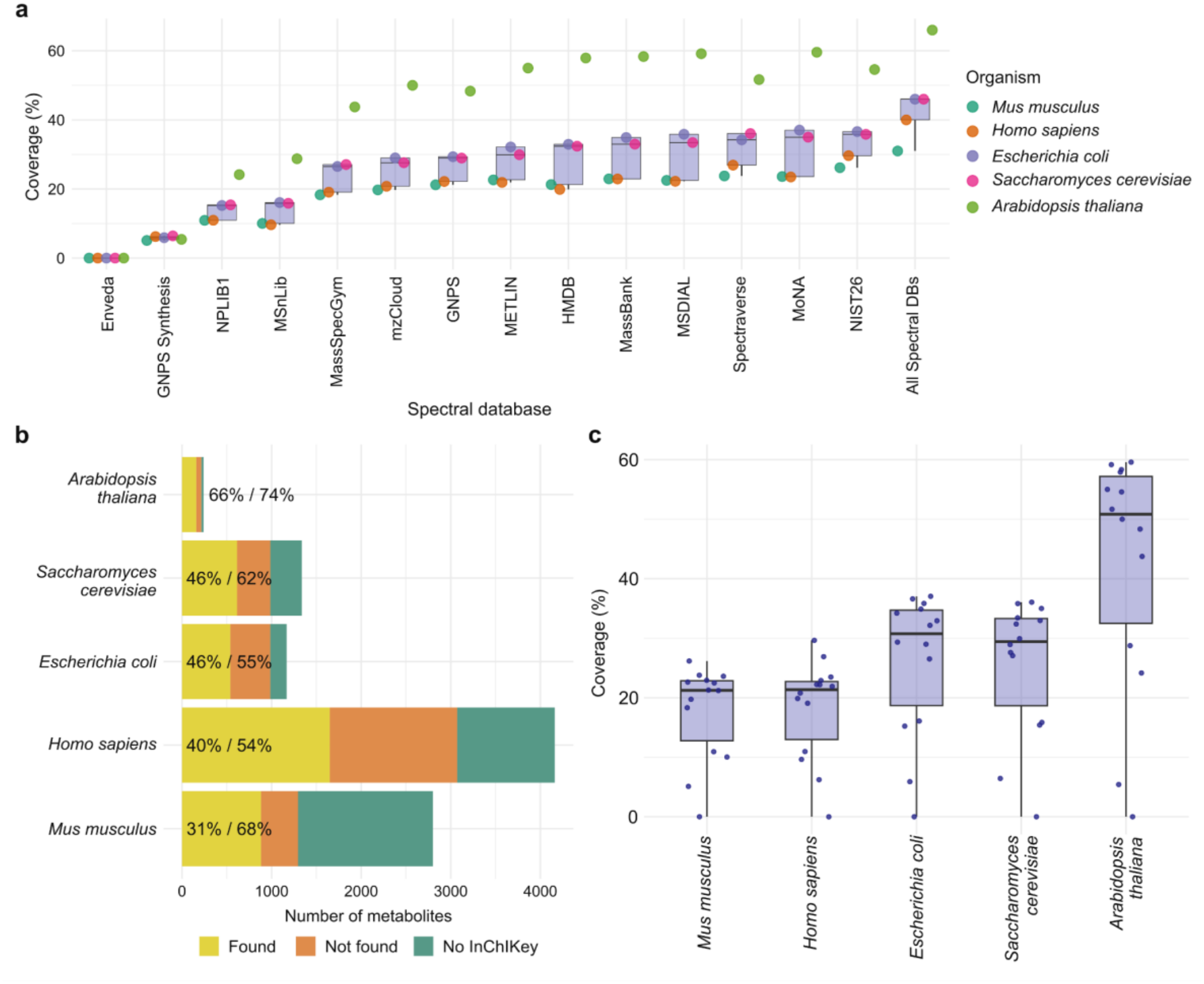
Coverage of genome-scale metabolic reconstructions by ESI-MS/MS spectral databases. **a)** Coverage of the metabolite sets from five model organisms (*Mus musculus, Homo sapiens, Escherichia coli, Saccharomyces cerevisiae* and *Arabidopsis thaliana*) across individual spectral databases and the combined collection of all spectral databases. Boxplots summarize the coverage distributions across databases, with individual points representing the coverage achieved by each database for the corresponding organism. **b)** Number of metabolites in each genome-scale metabolic reconstruction classified according to whether they were found in the combined spectral databases (Found; yellow), not found (Not found; orange), or lacked an available InChIKey and therefore could not be assessed by structure-based matching (No InChIKey; green). Percentages indicate coverage relative to the total number of metabolites (left) and to the subset with an available InChIKey (right). **c)** Distribution of coverage across individual spectral databases for each organism. Boxplots summarize the median and interquartile range, with individual points representing individual spectral databases.

Importantly, the extent of coverage was also influenced by the availability of structural identifiers in the GSMRs (Figure 3b). A substantial number of metabolites lacked an associated InChIKey and therefore could not be evaluated through structure-based matching. This was mainly because they were represented by generic structures specifying only part of the molecule, with the remainder represented as a variable substituent or radical (−R). Consequently, when coverage was calculated only among metabolites with an available InChIKey, the proportion represented in the combined spectral databases increased from 31% to 68% for *M. musculus*, from 40% to 54% for *H. sapiens*, from 46% to 55% for *E. coli*, from 46% to 62% for *S. cerevisiae* and from 66% to 74% for *A. thaliana*.

The distribution of coverage across individual spectral databases further revealed organism dependent differences (Figure 3c). *A. thaliana* showed the highest median coverage, whereas *M. musculus* and *H. sapiens* exhibited lower and similar values. *E. coli* and *S. cerevisiae* displayed intermediate coverage. Overall, these results indicate that the extent to which existing ESI-MS/MS resources represent metabolically relevant chemical space depends not only on the spectral databases considered, but also on the organism and the completeness of the structural annotations in the underlying metabolic reconstruction.

We next focused on the human genome-scale metabolic reconstruction to investigate redundancy and complementarity across spectral databases by examining the number of resources in which each metabolite was represented (Supplementary Figure 2). Of the 1,648 metabolites matched to at least one spectral database, 295 (17.9%) were found exclusively in a single resource, whereas the remaining 82.1% were represented in two or more spectral databases (Supplementary Figure 2a). The distribution was bimodal: one comprising metabolites represented in relatively few databases and another comprising metabolites found in 9–11 resources. Overall, 40.3% of matched metabolites were represented in at least nine spectral databases, reflecting, in part, concerted community efforts to share, integrate and openly disseminate experimental MS/MS data. We further investigated the contribution of individual databases to the unique spectral coverage and found that database-specific metabolites were primarily contributed by NIST26 (113 metabolites), Spectraverse (65) and mzCloud (52) (Supplementary Figure 2b).

To further investigate the metabolic context of spectral database coverage, we performed overrepresentation analysis of KEGG pathways using the available KEGG compound identifiers associated with each metabolite category in the human genome-scale metabolic reconstruction: Found, Not found and No InChIKey available. The three categories showed distinct pathway enrichment profiles (Supplementary Figure 3). Metabolites not represented in spectral databases were significantly overrepresented in four pathways (adjusted *p* < 0.05), including metabolism of xenobiotics by cytochrome P450 and chemical carcinogenesis–DNA adducts, as well as fatty acid elongation and degradation. To facilitate the use of these findings by the scientific community, we provide a list of metabolites with available InChIKeys from the genome-scale metabolic reconstructions that were not matched to any of the spectral databases examined (Supplementary File 2). Inspection of the unmatched metabolites revealed a significant representation of phosphorus-containing compounds (approximately 43% of unmatched entries), particularly phosphorylated metabolic intermediates and CoA derivatives. The latter alone accounted for approximately 21% of unmatched entries, consistent with the underrepresentation of fatty acid elongation and degradation identified by pathway enrichment analysis. Many of these compounds present challenges related to chemical instability (e.g., glutamate 5-phosphate, 5-phosphoribosylamine, and several semialdehydes), while others are specialized metabolic intermediates that have received limited experimental attention. Nevertheless, approximately 47% of unmatched entries had an associated commercial supplier (see Methods for details), with this proportion reaching 83.4% for CoA derivatives, suggesting that limited access to analytical standards alone cannot explain these coverage gaps. This list provides a starting point for prioritizing future experimental MS/MS data acquisition.

As expected, metabolites represented in spectral databases showed the broadest enrichment profile, with 46 significantly overrepresented pathways. These included amino sugar and nucleotide sugar metabolism, central carbon metabolism in cancer, and steroid hormone biosynthesis, alongside pathways involved in nucleotide metabolism, glycolysis/gluconeogenesis, the pentose phosphate pathway and bile secretion. Indeed, the coverage of metabolites in these enriched pathways was high, averaging 89.7 ± 7.1%. Finally, metabolites without an available InChIKey in GSMRs were enriched in seven pathways, particularly glycosphingolipid biosynthesis (lacto and neolacto series), fatty acid biosynthesis and N-glycan biosynthesis. This enrichment may partly reflect the frequent representation of metabolites in these pathways as generic structures with variable substituents (e.g., R-groups), precluding unambiguous structure matching.

In summary, these analyses reveal large gaps in the representation of chemical structures and metabolically relevant compounds across existing MS/MS spectral databases, highlighting the need for complementary approaches to expand spectral coverage. In this context, *in-silico* methods offer promising strategies to bridge the structure–spectrum gap, either by predicting MS/MS fragmentation spectra from molecular structures or by inferring chemical structures from experimental spectra. However, the performance and generalizability of machine learning models are strongly influenced by the characteristics and chemical space of their training data. Understanding the chemical diversity represented in current spectral databases is therefore essential to identify potential biases and coverage gaps that may condition model development and performance.

### 4. Chemical diversity of spectral databases

To address this, we characterized the chemical diversity of spectral databases using three complementary approaches: chemical ontology, molecular scaffolds, and molecular fingerprints.

#### Ontology-based chemical diversity

We first characterized the chemical composition of each database using ClassyFire, which assigns structures to a hierarchical chemical taxonomy. Database structures were cross-referenced by their 14-character InChIKey against a collection of 73.3 million annotated structures from PubChem, ZINC20, and Enamine REAL^23^. A total of approximately 144,000 structures (33.6% of all unique structures) could not be matched to this reference collection and were excluded from the ontology analysis (Supplementary Figure 4). These unmatched structures were primarily contributed by Enveda and GNPS Synthesis, and to a lesser extent by MS^n^Lib, GNPS and METLIN, with the unmatched METLIN entries consisting mostly of di- and tripeptides.

The distributions of ClassyFire superclasses revealed differences in chemical composition across databases (Figure 4a). Among the classified structures, organoheterocyclic compounds, benzenoids, organic acids and derivatives, and lipids and lipid-like molecules accounted for varying proportions of the databases. The absolute number of structures assigned to each superclass varied considerably between spectral databases. To capture differences in chemical profiles across databases, we calculated Shannon diversity indices based on the relative frequencies of ClassyFire superclasses and classes independently (Figure 4, column H). This index reflects both the number of represented categories and the evenness of their distribution, with higher values indicating greater chemical diversity. At the superclass level, mzCloud, METLIN and HMDB exhibited the highest entropy, reflecting broader and more balanced distributions across chemical families. In contrast, MS^n^Lib and Enveda showed the lowest values, largely due to their enrichment in organoheterocyclic compounds, with benzenoids also representing a substantial fraction. Interestingly, this pattern differed at the class level, particularly for MS^n^Lib, whose entropy increased substantially (H = 5.04), indicating greater diversity among classes despite its concentration in a narrower range of superclasses (Figure 4b). Conversely, Enveda and GNPS Synthesis exhibited comparatively low entropy at both levels, consistent with their more concentrated chemical composition and the contribution of synthetically generated compounds.

**Figure 4.**
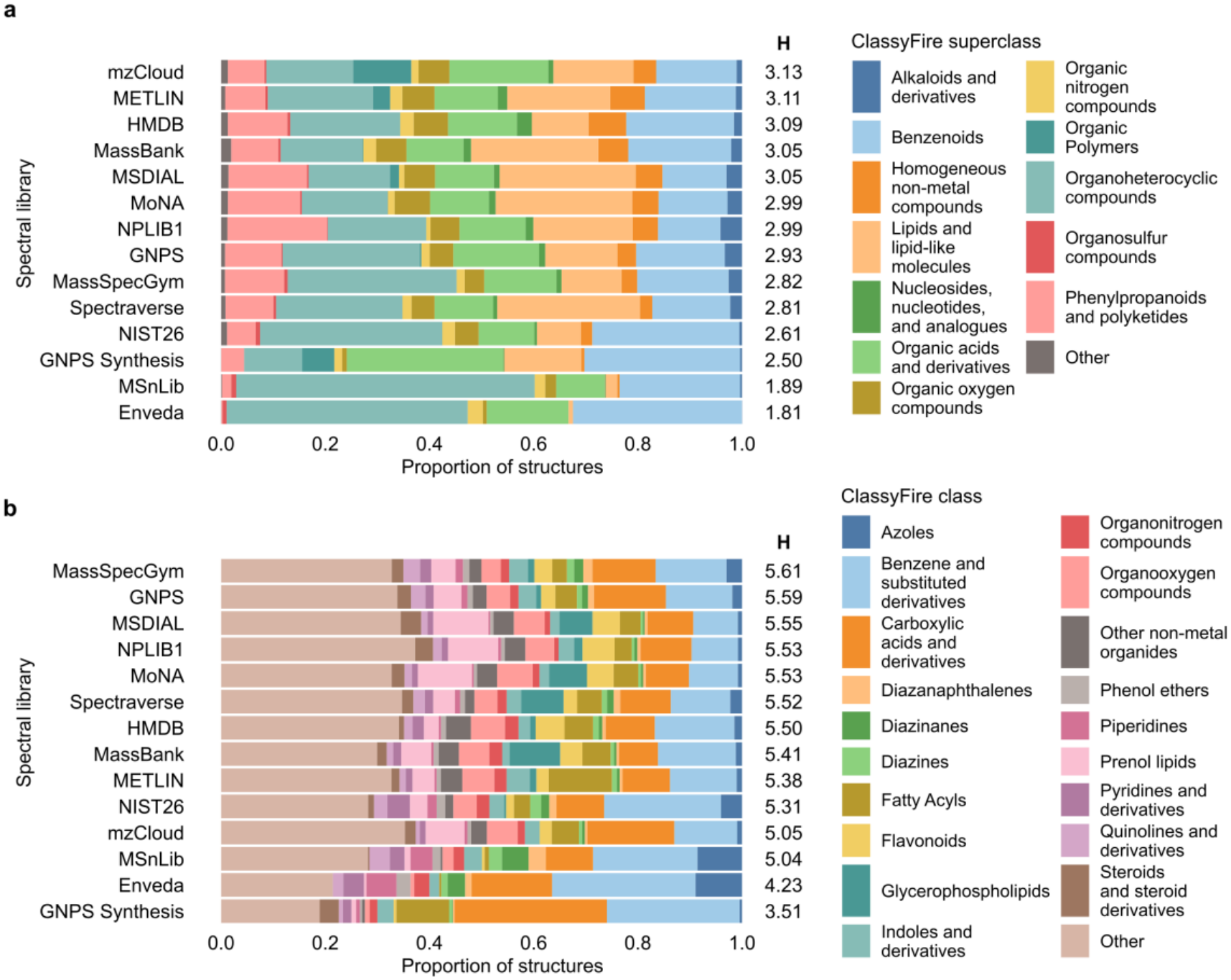
Chemical diversity of ESI-MS/MS spectral databases based on ClassyFire chemical ontology. **a)** Relative distribution of structures across ClassyFire chemical superclasses for each spectral database. **b)** Relative distribution across ClassyFire chemical classes. Bars represent the proportion of classified structures assigned to each category, with colors indicating the corresponding chemical superclass or class. Shannon diversity indices (H), calculated independently at each classification level, are shown alongside the bars. Higher entropy values indicate a greater number of represented chemical categories and/or a more even distribution among them. Databases are ordered by decreasing entropy within each panel. ClassyFire annotations were retrieved by matching structures to a precompiled reference collection of 73.35 million annotated compounds from PubChem, ZINC20 and Enamine REAL, using the first 14 characters of the InChIKey. Structures without a matching ClassyFire annotation were excluded from the analysis.

#### Scaffold-based chemical diversity

To complement the ontology analysis, we characterized the structural diversity of the spectral databases by extracting Bemis–Murcko scaffolds from molecular SMILES (Figure 5). These scaffolds retain the ring systems and linkers of a molecule while removing peripheral substituents; acyclic molecules yield an empty scaffold. Across all databases, we identified 185,003 unique scaffolds, revealing a power law frequency distribution (Zipf’s law), with a small number of scaffolds occurring in many structures and a long tail of increasingly rare scaffolds, including numerous scaffolds represented by only one or a few compounds (Figure 5a). Three exceptions to the trend were the empty scaffold (acyclic molecules), the 4-ring steroid-type scaffold and the benzene scaffold, whose frequencies substantially exceeded those of other scaffolds. This Zipf distribution was not only present in the aggregated spectral database but could also be observed in all individual databases (Supplementary Figure 5).

**Figure 5.**
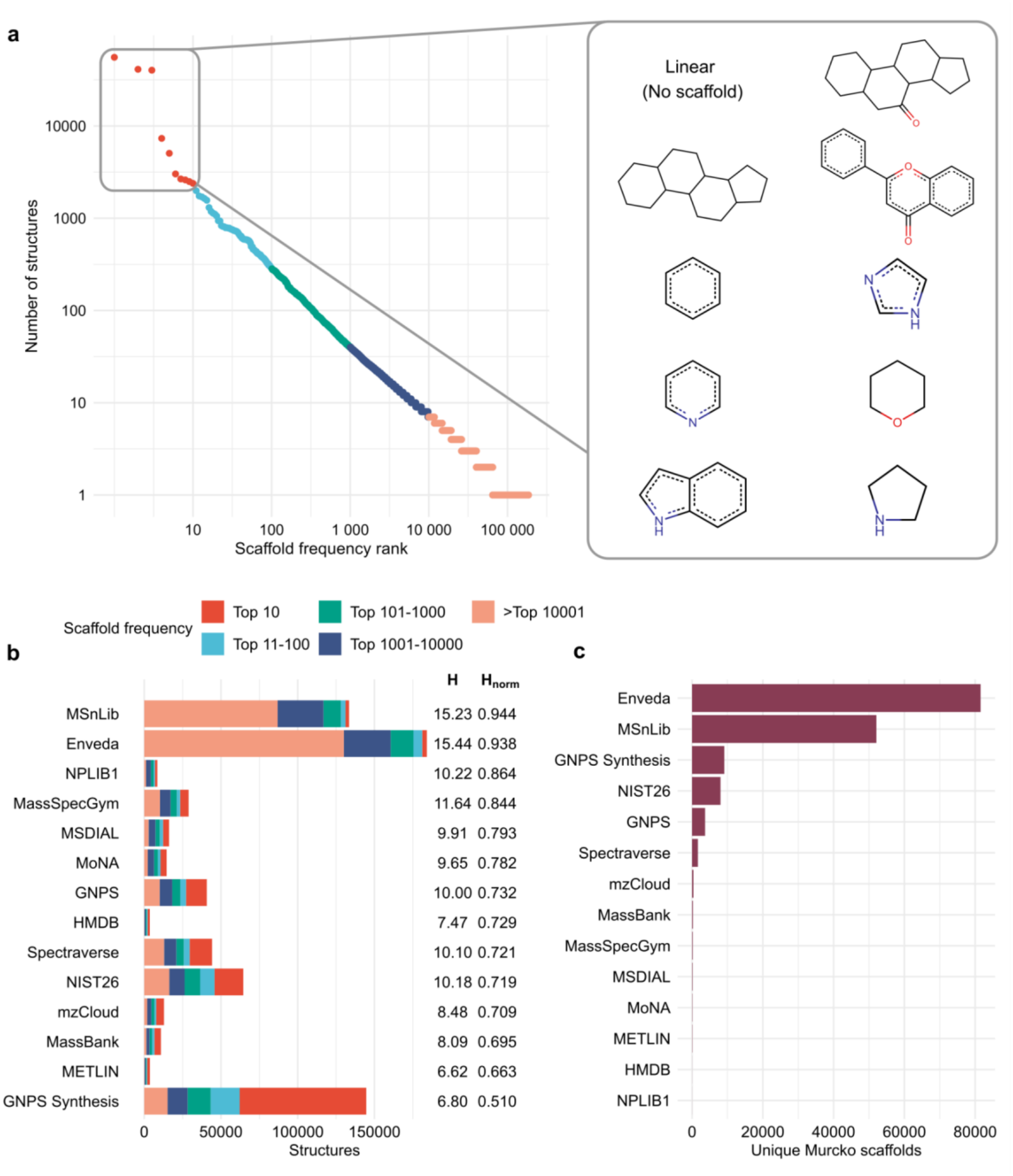
Bemis–Murcko scaffold diversity of MS/MS spectral databases. **a)** Rank–frequency distribution of the 185,003 unique scaffolds identified across 14 databases. Each point is one scaffold; the x-axis shows its frequency rank (1 = most frequent) and the y-axis the number of structures carrying it, both on log10 scales. Colours indicate the rank tiers used in panel b (ranks 1–10, 11–100, 101–1,000, 1,001–10,000 and >10,000). The inset shows the ten most frequent scaffolds in order of rank (read left to right and top to bottom). Linear (No scaffold) denotes acyclic molecules. **b)** Number of structures per database, with each bar divided by the global frequency rank tier of the scaffold of each structure (colors as in a). Structures are counted as the unique first block of InChIKey within each database. **c)** Number of unique Murcko scaffolds per database, defined as scaffolds not found in any other database.

Spectral databases differed in how their structures were distributed across the global scaffold frequency tiers (Figure 5b). Enveda and MS^n^Lib had the largest proportions of structures on rare scaffolds (rank >10,000: ∼71% and ∼65% of their structures, respectively) and the smallest proportions on the ten most frequent scaffolds (∼3% and ∼2%). In contrast, GNPS Synthesis was concentrated on the most frequent scaffolds, with ∼57% of its structures in the Top 10 tier, while NIST26, GNPS and Spectraverse showed intermediate profiles (∼25–40% in the Top 10 tier). The Top 10 tier comprises acyclic molecules, the steroid scaffold, benzene and other common mono- and bicyclic ring systems (Figure 5a, inset). This concentration is a deliberate consequence of the library’s reverse-metabolomics design: rather than sampling across distinct chemical scaffolds, GNPS Synthesis systematically derivatizes a small set of scaffolds already known to occur in biology, such as the steroid and carnitine cores, to maximize the number of plausible, biologically relevant structures generated per reaction^18,24–26^. Murcko scaffolds absent from every other database were unevenly distributed (Figure 5c). Overall, ∼158,000 of the 185,003 unique scaffolds were found in a single database, and Enveda (∼82,000) and MS^n^Lib (∼52,000) held ∼134,000 of them, in line with their large rare-scaffold segments in Figure 5b. GNPS Synthesis had one of the largest numbers of structures (∼145,000) but few novel scaffolds, consistent with its concentration on frequent scaffolds. The remaining databases had fewer than ∼1,000 novel scaffolds each.

#### Chemical space diversity based on molecular fingerprints

To further investigate the chemical diversity of the spectral databases, we performed a complementary analysis based on ECFP4 molecular fingerprints (Morgan, radius=2, 2048 bits), which capture structural similarities between compounds. Using the #Circles metric^27^, we estimated how broadly the compounds in each database were distributed across chemical space. In simple terms, this metric provides an indication of how many distinct regions of chemical space are represented, with higher values indicating broader structural diversity. We applied different thresholds to examine this diversity at different levels of structural similarity (Figure 6a).

**Figure 6.**
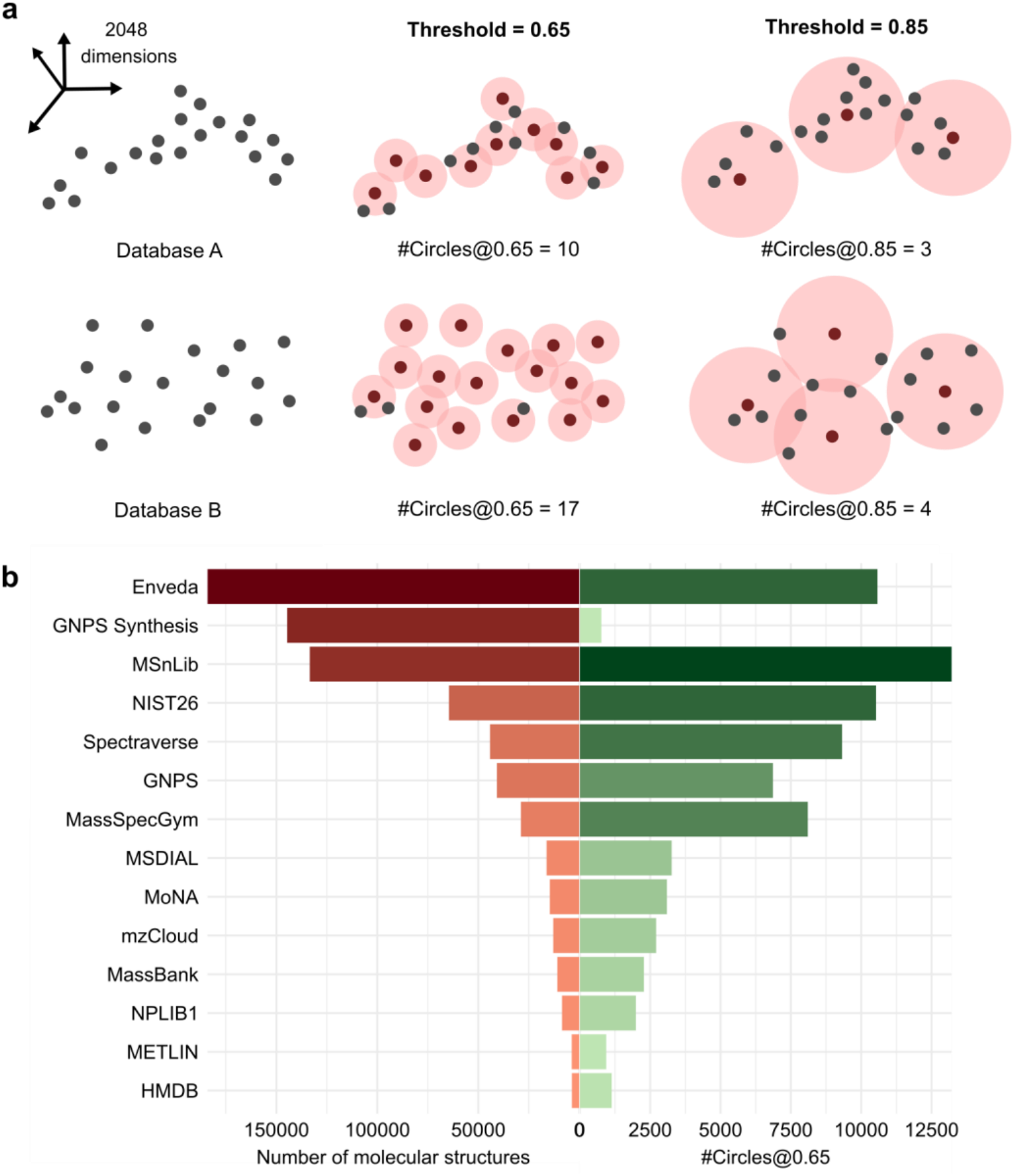
Coverage of chemical space by MS/MS spectral databases measured with #Circles. **a)** Schematic of the metric for two toy databases in the 2,048-dimensional ECFP4 space (displayed in two dimensions). For a given Tanimoto distance threshold, #Circles is the largest number of molecules (red, circle centers) that can be selected so that every pair is farther apart than the threshold. Raising the threshold from 0.65 to 0.85 enlarges the circles and lowers the count (Database A: 10 → 3; Database B: 17 → 4). **b)** Number of unique molecular structures (left) and #Circles@0.65 (right) per database, ordered by number of structures. Color intensity scales with bar length.

The results revealed that database size was not necessarily related to the breadth of chemical space covered (Figure 6b). For example, GNPS Synthesis contained >144,000 unique structures but showed only 764 circles at the 0.65 threshold. In contrast, MS^n^Lib, with approximately 133,000 structures, reached 13,218 circles, indicating broader coverage of chemical space despite containing fewer compounds. Similarly, Enveda and NIST26 showed comparable numbers of circles (approximately 10,600), despite a nearly three-fold difference in the number of structures. MassSpecGym and Spectraverse also achieved relatively high values, reaching approximately 8,100 and 9,400 circles, respectively, with considerably smaller collections.

This analysis complemented the scaffold-based results, while revealing differences that are not captured by scaffold counting alone. For example, GNPS Synthesis showed both a strong concentration of compounds in a small number of common scaffolds and a low number of circles relative to its database size, consistent with limited structural diversity. In contrast, although Enveda contributed a large number of scaffolds not found in other databases (approximately 82,000), its number of circles was lower than that of MS^n^Lib. This suggests that many of its specific scaffolds may still represent structurally similar compounds. Thus, while scaffold analysis identifies distinct structural frameworks, the fingerprint-based approach also considers how similar or different these structures are from one another. Together, these complementary analyses provide a more complete picture of the chemical diversity represented in current spectral databases. Similar trends were observed using the other thresholds (0.75 and 0.85), although the total number of circles decreased (Supplementary Figure 6).

Finally, to provide a complementary visualization of the chemical space covered by the different spectral databases, we projected the ECFP4 fingerprints into a two-dimensional space using UMAP and the Tanimoto distance metric (Supplementary Figure 7). GNPS Synthesis showed a particularly distinctive distribution, occupying a region of the embedding space that was largely unrepresented by the other databases. In contrast, Enveda compounds were concentrated in a relatively dense region of the embedding, whereas the remaining databases showed more broadly dispersed distributions. These patterns provide an additional perspective on the differences in chemical space coverage among resources and complement the quantitative #Circles analysis.

### 5. Fragment ion richness and recurrence across MS/MS spectral databases

To complement the structural diversity analyses, we investigated the diversity and recurrence of experimentally observed fragment ions across spectral databases. Specifically, we sought to determine whether the broad representation of chemical structures in spectral databases translates into a similarly broad distribution of fragment ion signals, or whether fragment ion occurrences are dominated by a relatively small subset of recurrent *m/z* values. Recently, the latter has been partially explored for the full METLIN 960K collection^28^. Here, for this purpose, fragment ions with relative intensities above 0.5% of the base peak were grouped into 0.01 Da bins, and their frequency of occurrence was determined independently for each spectral database.

Despite significant differences in database size, chemical composition and structural diversity, all spectral libraries exhibited remarkably similar rank–frequency distributions of fragment ions, with power law-like scaling over several orders of magnitude. These distributions were characterized by a relatively small subset of highly recurrent fragment ions (the 50 most frequent fragment ions in each database are listed in Supplementary File 3) and a long tail of progressively less frequent signals (Figure 7a). Fragment richness varied considerably across databases, ranging from several tens of thousands (e.g., MS^n^Lib, GNPS Synthesis) to more than 100,000 distinct fragment ion *m/z* bins (e.g., NIST23, GNPS). Importantly, fragment ion richness should not be interpreted independently of the number of spectra, precursor mass distributions (Supplementary Figure 8), acquisition conditions, and spectral depth. GNPS Synthesis exhibited a pronounced recurrence of its highest-ranked fragment ions, with the most frequent signal occurring in more than half of its spectra. This observation is consistent with the design of GNPS Synthesis, in which many compounds are generated around a relatively limited set of molecular scaffolds. In contrast, the most frequent fragment ions in most other databases occur in approximately 7–25% of spectra.

**Figure 7.**
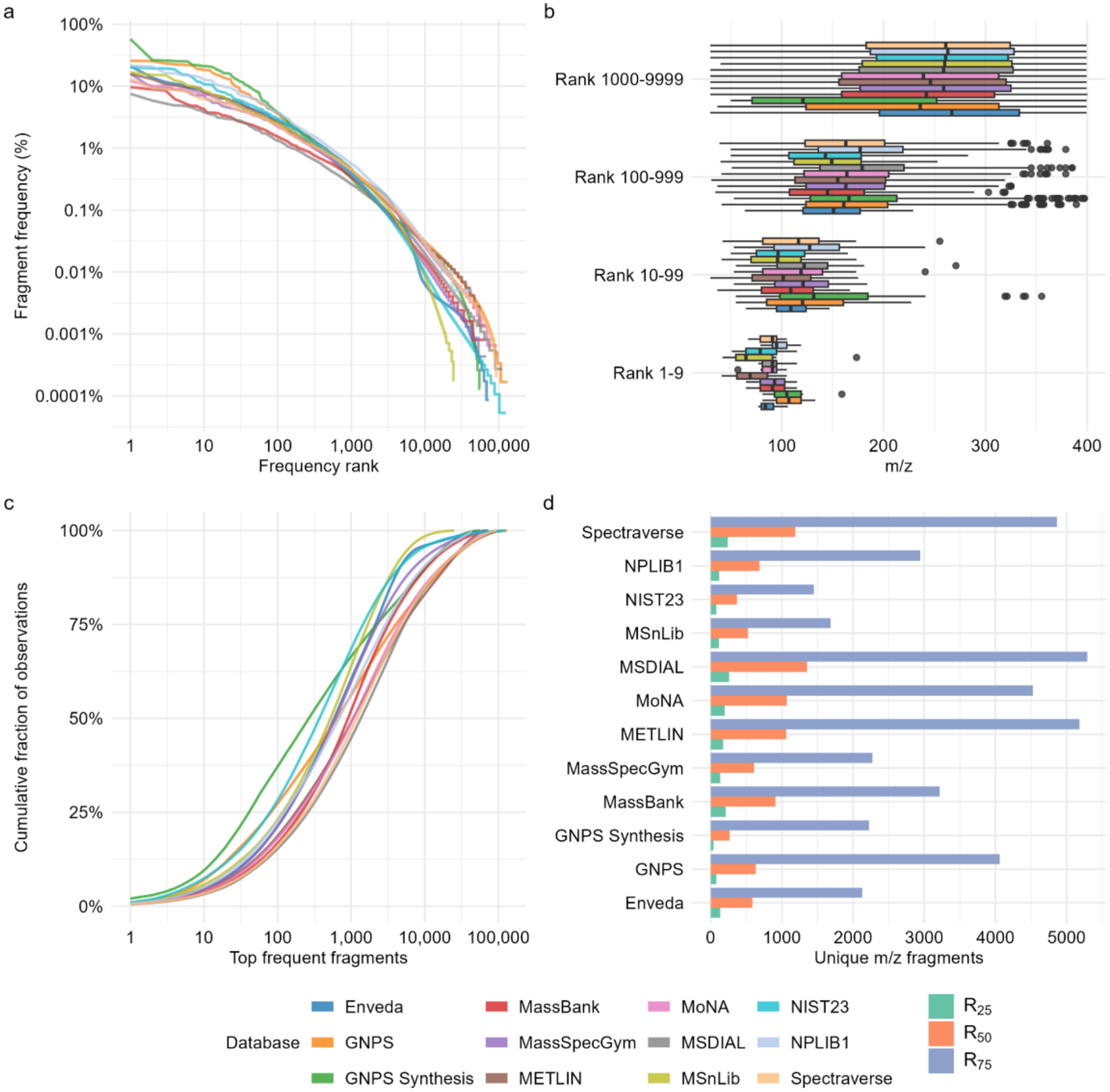
Fragment ion richness and recurrence across ESI-MS/MS spectral databases. Fragment ions with relative intensities greater than 0.5% of the base peak were grouped into 0.01 Da *m/z* bins and analyzed independently for each spectral database. **a)** Rank–frequency distribution of fragment ions, ordered from most to least frequent. Frequency is expressed as the percentage of spectra containing each fragment ion. Both axes are shown on a logarithmic scale. **b)** Distribution of fragment ion *m/z* values grouped into four frequency-rank intervals (1–9, 10–99, 100–999 and 1,000–9,999). Boxplots show the median, interquartile range and individual outliers, illustrating the relationship between fragment ion mass and recurrence. **c)** Cumulative fraction of all fragment ion observations accounted for by the most frequent fragment signals, ranked in decreasing order of frequency. The horizontal axis is shown on a logarithmic scale. **d)** Minimum number of distinct fragment ions required to account for 25% (R_25_), 50% (R_50_) and 75% (R_75_) of all fragment ion observations within each spectral database. Lower values indicate a greater concentration of observations among highly recurrent fragment signals. Databases are ordered by decreasing R_50_.

Interestingly, fragment ion recurrence was strongly associated with fragment *m/z* across all spectral databases, regardless of their chemical composition (Figure 7b). The ten most frequent fragment ions were predominantly concentrated around or below *m/z* 100, whereas progressively less frequent ions exhibited higher median *m/z* values and broader mass distributions. This pattern is consistent with the generation of common low-mass product ions from shared structural motifs across chemically diverse precursor molecules, whereas higher mass product ions may retain larger and potentially more structure-specific portions of the precursor structure. Low mass ions, however, are not necessarily structurally uninformative; some can be highly diagnostic of chemical classes.

Although most spectral databases contain tens of thousands of distinct fragment ion signals, only approximately 150–520 occur in more than 1% of spectra. To quantify the predominance of recurrent fragment ions, we examined their cumulative frequency distributions and determined the minimum number of distinct fragment ions required to account for 25%, 50% and 75% of all fragment ion occurrences across spectra within each database (R_25_, R_50_ and R_75_, respectively; Figure 7c). Substantial differences were observed across spectral databases. GNPS Synthesis exhibited the lowest R_25_ and R_50_ values, with only 41 and 266 distinct fragment ions accounting for 25% and 50% of all observations, respectively. In contrast, MSDIAL required five to six times as many signals (258 and 1,353, respectively) to account for equivalent proportions. NIST23 and MS^n^Lib required the fewest distinct fragment ions to account for 75% of all observations (1,446 and 1,684, respectively). Conversely, MSDIAL, METLIN and Spectraverse required approximately 5,000 distinct fragment ions to reach the same cumulative fraction.

These patterns did not reflect the structural diversity of individual databases. For example, despite the large scaffold diversity of MS^n^Lib and Enveda (Figure 5b,c), relatively few distinct fragment ions (1,684 and 2,128, respectively) accounted for 75% of their fragment ion observations. In contrast, collections with fewer molecular structures, such as MSDIAL and Spectraverse, exhibited a more even distribution of fragment ion occurrences.

Together, these results reveal a highly heterogeneous representation of fragment ions across MS/MS spectral resources, irrespective of their structural composition. Thus, increasing the number of compounds and spectra does not necessarily translate into a proportionally broader repertoire of experimentally observed fragment ions.

## Discussion

Public and freely downloadable, and commercial MS/MS spectral libraries now collectively cover more than 500,000 unique structures, based on the resources analysed in this study and excluding the full METLIN 960K collection^12^. Nevertheless, our results reveal a substantial gap between the chemical space represented in spectral libraries and that catalogued in structural databases and metabolic reconstructions often used for annotation in metabolomics experiments. Even after combining multiple spectral libraries, more than 90% of the structures catalogued in structural databases and approximately 30–40% of the metabolites represented in genome-scale metabolic reconstructions remained without a matching experimental MS/MS spectrum in the surveyed resources.

Assessing spectral database coverage against the chemical space represented in structural databases may provide an overly pessimistic picture of the progress made over the past decade. This does not reflect a lack of growth in spectral resources, which have, in fact, expanded considerably. Indeed, the number of unique molecular structures represented in the spectral resources surveyed has increased more than 20-fold, from 27,622 reported by Vinaixa et al. in 2016^19^ to 569,473 in the present study. However, a substantial proportion of this expansion has been driven by collections of synthetically generated compounds, such as Enveda, MS^n^Lib and GNPS Synthesis, which differ in their design rationale. Enveda samples the Enamine REAL chemical space to provide spectra of drug-like compounds for computational applications^15^, independently of their expected biological occurrence. In contrast, GNPS Synthesis uses biologically plausible reactions involving known endogenous metabolites, drugs and their predicted biotransformation products to explore the uncharacterized metabolome. Several compounds generated through this approach have been validated in biological systems, including bile acid conjugates^24^, acylcarnitines^18^, microbial 3-hydroxy N-acyl amides^26^ and alkamines revealing previously unrecognized aspects of steroid and drug metabolism^25^. This strategy illustrates the distinction between global and local structural diversity: despite its comparatively low chemical class and scaffold diversity (Figures 4–6), GNPS Synthesis diversifies selected molecular frameworks through biologically plausible transformations. Its limited global diversity should therefore not be equated with limited biological relevance, but rather interpreted as a targeted exploration of biologically relevant chemical space. Its scaffold coverage is expected to expand as additional precursor structures and reaction classes are incorporated.

METLIN further illustrates the distinction between database size and chemical composition. The version examined here, distributed as Agilent’s PCDL and Bruker’s MetaboBASE Personal Library, more closely reflects the METLIN collection available between 2012 and 2018^11,29^. The full METLIN 960K collection^12^, which could not be included in our analysis, contains 958,450 compounds, approximately 75% of which fall within the 300–500 Da molecular weight range and only 1% below 200 Da. This distribution is more characteristic of high-throughput screening libraries than of endogenous metabolite and natural product collections, consistent with the predominance of drug-like compounds in METLIN 960K. Consequently, incorporating METLIN 960K would substantially increase the number of structures with experimental MS/MS spectra but might contribute relatively little to the coverage of structural databases and genome-scale metabolic reconstructions, consistent with our observations for Enveda.

Similarly, the expansion of structural databases such as HMDB through computational prediction of potential metabolites based on known compounds and plausible biochemical transformations^30^ has increased the number of catalogued structures lacking experimental confirmation. In the HMDB version examined here, 128,892 entries were classified as *Predicted* and 98,854 as *Expected but not quantified*, compared with only 20,627 as *Detected*. Although predicted and expected compounds are not necessarily absent from biological systems, these figures highlight the disparity between the ease of generating candidate structures and the challenges of confirming their biological occurrence, obtaining analytical standards and acquiring reliable experimental MS/MS spectra.

Taken together, these observations highlight the importance of prioritizing future spectral acquisition according to chemical space coverage and biological relevance. This is particularly relevant for genome-scale metabolic reconstructions of widely studied model organisms, for which a substantial proportion of metabolites still lack matching experimental MS/MS spectra in the resources examined here. The list of unmatched metabolites provided in Supplementary File 2 offers a practical starting point for prioritizing compounds for experimental characterization. In fact, matching their InChIKeys against PubChem records revealed commercial suppliers for 43.5% of these compounds in the human reconstruction (618 out of 1422 compounds classified as “Not found” in Figure 3), suggesting that a large fraction of these coverage gaps could be addressed using commercially available standards. This list could also guide the application and further development of *in silico* spectrum prediction tools, such as GLACIER^31^, ICEBERG^32,33^ and SPHERE-MS^34^. By making these coverage gaps and their associated chemical identifiers available, we aim to facilitate coordinated, community-driven efforts to expand experimental spectral resources and improve the representation of biologically relevant chemical space in metabolomics.

Beyond coverage, our characterization of chemical and spectral diversity also has important implications for the development and evaluation of machine learning models for MS/MS spectral annotation. The three complementary approaches based on chemical ontology, Bemis–Murcko scaffolds and molecular fingerprints, showed that database size alone does not describe the chemical diversity represented by a spectral resource. For example, Enveda contributed more database specific scaffolds than MS^n^Lib (approximately 82,000 versus 52,000), yet showed fewer circles (approximately 10,600 versus 13,200). This indicates that many distinct scaffolds does not necessarily translate into broader chemical space coverage, since different scaffolds may still correspond to structurally similar compounds. Similarly, more than half of the structures in GNPS Synthesis were represented by just ten scaffolds, reflecting the high concentration of compounds within a limited set of structural frameworks.

Likewise, our analysis of fragment ion frequency distributions reveals an additional dimension of diversity within experimental MS/MS spectral resources. Despite the substantial differences in structural composition across the surveyed databases, a considerable proportion of all fragment ion observations could be attributed to a relatively small subset of recurrent *m/z* values, predominantly in the low-mass range. However, our results contrast with the recently reported characterization of fragment ion recurrence by Uritboonthai et al.^28^, who identified a shared fragmentation vocabulary of 56 recurrent product ion formulas across the 958,450 compounds of METLIN 960K. Their reported rank–frequency distribution declines sharply beyond approximately rank 30, with individual ions occurring in fewer than 0.01% of compounds beyond the top 56 recurrent product ion formulas. In contrast, the distributions observed across the spectral databases examined here reveal a considerably richer fragmentation landscape. In 11 of the 12 spectral databases, including a version of METLIN with more than 13,000 metabolites, even the 56 most frequent fragment ions were insufficient to account for 25% of all observations, while hundreds to thousands of distinct signals were required to reach 50% or 75%. Although methodological differences prevent a direct quantitative comparison, our findings challenge the generalizability of such a restricted fragmentation vocabulary beyond METLIN 960K. While convergent fragmentation is clearly a widespread phenomenon, its occurrence should not obscure the richness and complexity of experimentally observed fragmentation across spectral resources with different chemical compositions.

Our findings have important implications for training and evaluating machine learning models for metabolite annotation. Database size alone may overestimate the diversity available for model training, as numerous compounds may share common molecular scaffolds and generate recurrent fragment ions. Furthermore, structural overlap between training and test sets may lead to optimistic estimates of model generalizability. Scaffold-based partitioning can mitigate this issue, although scaffold identity is only an approximate measure of structural similarity. Alternative criteria, such as maximum common edge substructure (MCES)^35^, as implemented in MassSpecGym^13^, offer complementary strategies.

Although we did not directly evaluate machine learning models, our results suggest that reporting scaffold frequency distributions, fingerprint-based diversity metrics (e.g., #Circles) and fragment ion frequency distributions alongside conventional performance metrics would provide a more informative characterization of training and test datasets. Stratifying model performance by scaffold and fragment ion frequencies in the training dataset could further help distinguish the ability to generalize to unfamiliar chemical structures from the ability to predict less frequently observed fragmentation signals.

Ultimately, progress in MS/MS spectral resources should be assessed not only by the number of compounds and spectra accumulated, but also by the biological relevance, chemical diversity, structural novelty and complementary fragmentation information they contribute. These properties define the breadth of experimental reference coverage and may influence the ability of machine learning models to generalize to previously uncharacterized chemical structures and fragmentation behavior.

## Methods

### Spectral database preprocessing

Spectral data were downloaded from their respective public repositories whenever available. For resources with restricted access, spectral data or compound metadata were obtained from licensed in-house libraries or provided directly by the database owners. MGF and MSP files were imported into the R environment using the Spectra package (v1.18)^36^, with the MsBackendMgf (v1.16) and MsBackendMsp (v1.18) packages, respectively, for spectral data parsing and processing. Database-specific acquisition and preprocessing procedures are described below.

#### GNPS and GNPS Synthesis

Individual spectral sublibraries were downloaded in MGF format from <u>GNPS</u> on June 24, 2026. Spectral metadata and peak information were extracted directly from the MGF files. The MSNLIB-POSITIVE and MSNLIB-NEGATIVE sublibraries were excluded because MS^n^Lib was analyzed independently. Sublibraries tagged as IMPORT were also excluded. GNPS Synthesis comprised GNPS-SYNTHESIS-CARNITINES^24^ and all partitions of MULTIPLEX-SYNTHESIS-LIBRARY^18,25,26^ , whereas GNPS comprised the remaining sublibraries tagged as GNPS or GNPS-PROPAGATED.

#### HMDB

Spectra were downloaded in XML format from the <u>HMDB repository</u> (RRID:SCR_007712) on June 26, 2026. A dedicated R parser was implemented to extract spectral metadata and peak information.

#### MassBank

Spectra from release 2026.03 were downloaded in MSP format from the MassBank repository (RRID:SCR_015535) on June 26, 2026.

#### MSDIAL

Experimental MS/MS spectral libraries (VS19, positive and negative ionization modes) were downloaded in MSP format from the MSDIAL repository on June 4, 2026.

#### MS^n^Lib

Compound metadata were assembled by combining DIANA library metadata provided directly by the MS^n^Lib team with metadata from nine libraries available as a Parquet file in the <u>Zenodo repository</u>^37^ (Version v8). Available spectra were downloaded from the same repository in MGF format on August 8, 2026.

#### MoNA

Experimental LC-MS/MS spectra were downloaded in MSP format from the <u>MoNA repository</u> on June 26, 2026. This release did not include the Enveda-180 spectral library, which was subsequently deposited in MoNA and analyzed separately in this study.

#### Enveda

Compound metadata for the Enveda-180 library were provided directly by Enveda in April 2026, before its public release. Experimental spectra were subsequently downloaded in MSP format from MoNA on November 23, 2026.

#### MassSpecGym

Spectra from MassSpecGym (v1.5) were downloaded in MGF format from the Hugging Face repository on November 26, 2026.

#### Spectraverse

Spectra from Spectraverse (v1.0.2) were downloaded in MGF format from Zenodo^38^ on June 22, 2026.

#### NIST23 and NIST26

NIST23 spectra and associated metadata were obtained from a commercially purchased, licensed copy of the NIST23 library using the export functionality of NIST’s MS Search software. Data were exported in the native MSPEC format provided by the software and subsequently processed for the analyses described in this study. Compound metadata for NIST26 were provided directly by the NIST team.

#### METLIN

Spectra and associated metadata were extracted from an in-house copy of the Agilent-METLIN library. This collection should not be confused with the more recent METLIN 960K or METLIN Core collections, neither of which could be included in this study.

#### mzCloud

Compound metadata were downloaded from the <u>mzCloud statistics repository</u> (RRID:SCR_014669) on April 29, 2026. The LC/MS Reference and LC/MS Autoprocessed libraries were combined into a single compound collection.

### Structural databases

Chemical structures from structural databases were retrieved from their respective repositories using the following releases:

**HMDB (v5.0):** SDF format, downloaded on February 2, 2026, from the <u>HMDB repository</u>. **ChEBI (release 249):** SDF format, downloaded on February 11, 2026, from the <u>EMBL-EBI repository</u>. **LIPID MAPS Structure Database (LMSD):** TSV format, downloaded on July 3, 2026, from the <u>LIPID MAPS repository</u>. **LOTUS (v11):** CSV format, downloaded on May 14, 2026, from <u>Zenodo</u>^39^. **COCONUT (release 02-2026):** CSV format, downloaded on February 13, 2026, from the <u>COCONUT repository</u>. **NORMAN SusDat (vNORMAN-SLE-S0.0.6.1):** CSV format, downloaded on July 13, 2026, from <u>Zenodo</u>^40^. **PubChemLite (v2.8):** CSV format, downloaded on February 16, 2026, from <u>Zenodo</u>^41^.

### Structural matching and compound identification

Molecular structures were represented using the first 14 characters of the InChIKey, corresponding to its molecular connectivity block. InChIKeys were retrieved directly from the available spectral metadata or, when unavailable, generated from molecular SMILES using Open Babel (v3.1.1). Structures sharing the same connectivity block were treated as equivalent for the purposes of structural matching, deduplication and database coverage analyses. This approach allows comparisons at the molecular connectivity level without distinguishing stereochemical variants, which are generally difficult to discriminate using conventional MS/MS spectra alone.

### Genome-scale metabolic reconstructions (GSMR)

Four metabolic models were used in this study: the *Escherichia coli* K-12 model iML1515^42^; version 9.1.0 of the *Saccharomyces cerevisiae* S288C model Yeast9^43^; version 1.19.0 of the human metabolic model HumanGEM^44^; and the mouse metabolic model iMM1865^45^. All models were retrieved in SBML format. The *E. coli*, *H. sapiens*, and *M. musculus* models were obtained from the MetExplore web server^46^, whereas the *S. cerevisiae* model was retrieved directly from the <u>Yeast-GEM GitHub repository</u> (https://github.com/sysbiochalmers/yeast-gem).

All SBML models contained metabolite annotations referencing MetaNetX through the metanetx.chemical namespace, enabling metabolite identifier reconciliation across models and databases using standardized identifiers based on chemical structures, such as InChI^47^.

MetaNetX identifiers were extracted from the SBML models using the Met4J toolbox (https://forge.inrae.fr/metexplore/met4j), specifically the *ExtractAnnotations* application (version 2.4.0). The extracted MetaNetX identifiers were subsequently used to query the MetaNetX SPARQL endpoint (https://rdf.metanetx.org/sparql) to retrieve the corresponding InChIKey values. The SPARQL queries and Met4J application parameters are provided in the supplementary Jupyter notebook.

### KEGG pathway overrepresentation analysis

Metabolites from the human genome-scale metabolic reconstruction with available KEGG (RRID:SCR_012773) compound identifiers were selected for pathway overrepresentation analysis. Metabolites were classified into three categories according to their matching status against the combined MS/MS spectral database: Found, Not found and No InChIKey available. Compound–pathway associations for human metabolic pathways (hsa) were retrieved through the KEGG REST API using the KEGGREST R package (v1.48.0). Pathway overrepresentation was assessed independently for each metabolite category using the hypergeometric test implemented in the clusterProfiler R package (v4.16.0; RRID:SCR_016884), with all KEGG-annotated metabolites in the reconstruction serving as the background universe. P-values were adjusted for multiple testing using the Benjamini–Hochberg false discovery rate (FDR) correction. Pathways with an adjusted p-value < 0.05 were considered significantly overrepresented.

### Shannon diversity index

Chemical diversity was assessed using the Shannon diversity index^48^, calculated from the relative frequencies of structural categories, including ClassyFire superclasses, classes and Bemis–Murcko scaffolds. The index and its normalized version were defined as:

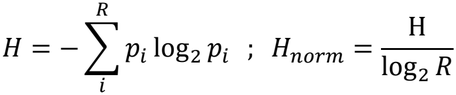

where (R) is the total number of distinct categories represented in a database and *p_i_* is the relative frequency of category (i). The Shannon diversity index accounts for both the number of represented categories (richness) and the evenness of their frequency distribution. Higher values indicate a larger number of categories and/or a more even distribution of structures among them. The normalized index, spanning from 0 to 1, scales the diversity index dividing it by the maximum possible entropy given R categories.

### Fingerprint-based chemical diversity (#Circles)

Molecular structures with available SMILES were represented using ECFP4 circular fingerprints (Morgan fingerprints, radius = 2, 2,048 bits)^49^. Chemical space coverage was quantified using the #Circles metric^27^ , which, for a set of molecular fingerprints (S), a distance function (d) and a threshold (t), is defined as the size of the largest subset (*C* ⊆ *S*) satisfying:

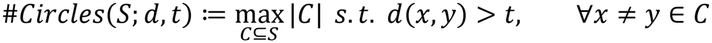

Conceptually, this corresponds to identifying the maximum number of non-overlapping circles of diameter (t), each centered on a molecule represented in chemical space (Figure 7a). An R-based implementation of the original algorithm was developed to approximate this maximum. Briefly, the list of *N* fingerprints was randomly shuffled using a predefined random seed and sequentially evaluated against a growing set of circle centers *C*. A fingerprint *n_i_* was added to *C* if its distance to every previously selected center exceeded the threshold (t):

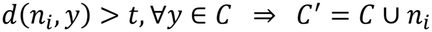

Jaccard distance, equivalent to one minus the Tanimoto similarity for binary fingerprints, was used with thresholds of 0.65, 0.75 and 0.85, corresponding to Tanimoto similarities below 0.35, 0.25 and 0.15, respectively, between selected centers. Lower distance thresholds provide a finer-grained representation of chemical space and generally yield higher #Circles counts, whereas higher thresholds capture diversity at a broader structural scale.

The computational cost of the algorithm depends on both the number of input fingerprints and the selected threshold. Lower thresholds generally increase the number of circle centers and, consequently, the number of pairwise distance calculations, with worst-case computational complexity approaching *O*(*N*^2^).

### UMAP projection of molecular fingerprints

ECFP4 molecular fingerprints were projected into a common two-dimensional space using Uniform Manifold Approximation and Projection (UMAP), implemented through the uwot (v0.2.5) and rnndescent (v0.2.0) R packages. Approximate nearest-neighbor identification was performed using the nearest-neighbor descent algorithm and Jaccard distance, with the UMAP parameters n_neighbors = 60 and min_dist = 0.1. To visualize differences in the distribution of compounds across chemical space, relative compound densities were estimated on a hexagonal grid for each spectral database.

### Chemical ontology annotation

Chemical ontology annotations were assigned using a precompiled collection of 73.35 million ClassyFire annotations assembled from PubChem, ZINC20 and Enamine REAL^23^ (<u>Zenodo repository</u>). This collection was used as an alternative to direct annotation through the ClassyFire web API due to its request-rate limitations. Structures were matched against the reference collection using the first 14-character InChIKey blocks. The relative frequencies of ClassyFire superclasses and classes were calculated independently for each spectral database, excluding structures for which no ontology annotation could be retrieved.

### Bemis–Murcko scaffold analysis

Bemis–Murcko scaffolds were extracted from molecular SMILES using RDKit (v2023.9.5) to characterize the diversity of the underlying structural frameworks represented in spectral databases. Stereochemical information was explicitly ignored, consistent with our use of 14-character InChIKey throughout. These scaffolds retain molecular ring systems and their connecting linkers while removing peripheral substituents. Acyclic compounds were assigned an empty scaffold.

### Commercial availability catalogue assembly

Analytical-standard catalogue records were assembled from the PubChem (RRID:SCR_004284) CURRENT-Full snapshot retrieved from the NCBI FTP server on 19 November 2026. Four bulk table files were used: SID-Map.gz, which enumerates every substance identifier (SID) together with its depositor, depositor-supplied registry identifier and standardized compound identifier (CID); CID-InChI-Key, CID-SMILES.gz, and CID-Title.gz. A curated list of 21 commercial suppliers of analytical and synthetic chemicals (including Sigma-Aldrich, LGC Standards, TCI, Thermo Fisher Scientific and Cayman Chemical) was created from the file Substance/Extras/Source-Names to resolve their display names to database identifiers (e.g. LGC Standards to ID15699). The 351.9 million SID-Map entries were then parsed, retaining 3,304,344 substances.

Records were keyed on the full 27-character InChIKey. Substances lacking a standardized CID (369,876; 11.2%) could not be assigned an InChIKey and were excluded. Joins were executed in DuckDB v2.0.0 under Python 3.11.2, yielding two tables: a compound table of 124,456,624 InChIKey-indexed rows (CID, isomeric SMILES, title and catalogue-presence flags) and a catalogue table of 2,934,468 rows linking each InChIKey to supplier, brand, registry identifier and SID.

## Data and code availability

All Python (.py and .ipynb) and R (.R and .Rmd) scripts used in this article are available on GitHub at https://github.com/RogerGinBer/ReviewSpectralDatabases. Intermediate precalculated files, such as InChIKey identifier tables, SBML GSMR models, Murcko-Bemis scaffolds, and ECPF4 fingerprints are available on Zenodo at <u>10.5281/zenodo.24780280</u>. Due to licensing restrictions with Agilent-METLIN and NIST23 databases, the full spectral metadata table used in Figure 1 cannot be provided by the authors; however, a reduced version of this table using only open-licensed databases is provided on Zenodo.

## Acknowledgments

This research was funded by grants PID2022-136226OB-I00 (MV and OY), TED2021-132635B-I00 (OY) and PDC2021-121799-I00 (OY) funded by MICIU/AEI/10.13039/501100011033 and European Union NextGenerationEU/PRTR, and 2021SGR842 (OY and MV) from the Government of Catalonia, and by the European Union NextGenerationEU/PRTR. RG has received funding from the Government of Catalonia grant agreement No. 2023FI-100350. TP was supported by the European Union’s Horizon Europe program (ERC, TerpenCode, 101170268, and Czech AI Factory, 101314740).

## Disclosures

P.C.D. is a scientific co-founder of, holds equity in, and/or receives income from Ometa, Enveda, and Arome, with prior approval by UC San Diego. P.C.D. is also an advisor to Cybele, BileOmix, Sirenas, and Galileo Therapeutics. P.C.D. consulted for DSM animal health in 2023. T.P. is a co-founder of mzio GmbH and a consultant for Novogaia, Inc.

