## Supplementary Material for "Beyond database size: chemical coverage and diversity of tandem mass spectrometry databases for metabolomics"

* Corresponding author: oscar.yanes@urv.cat

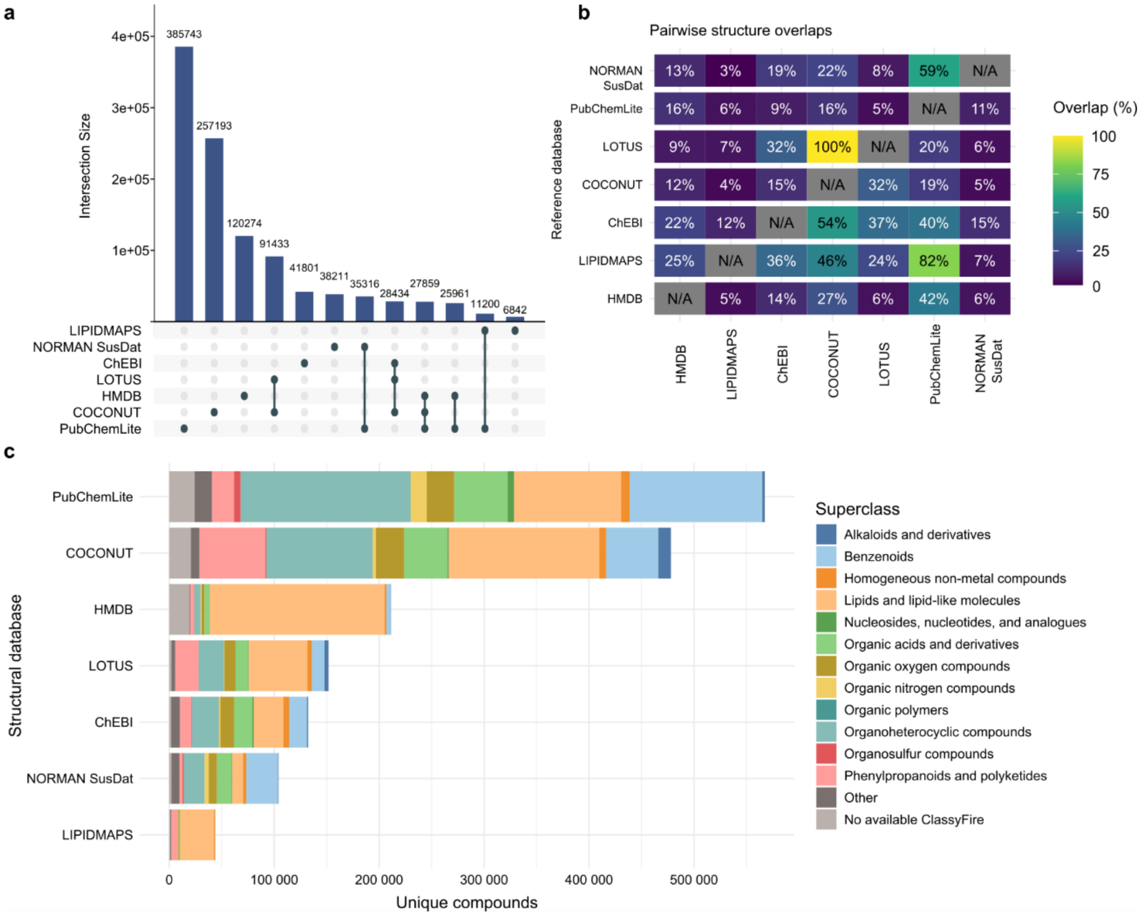


**Supplementary Figure 1. Structural databases overview.** a) UpSet plot of the 20 most abundant metabolite overlap groups (intersections) across structural databases. b) Pairwise overlaps between structural databases using the first InChIKey block (14 characters). Percentages are row-normalized. Each cell represents the percentage of the row (reference) database that is also found in the column database. Because the denominator changes with the row, the matrix is directional: the percentage of HMDB found in LIPID MAPS is not the same as the percentage of LIPID MAPS found in HMDB. c) Chemical ontology composition of structural databases according to ClassyFire superclasses. Absolute number of molecular structures assigned to each superclass in each database. Structures without an available ClassyFire annotation are shown as No available ClassyFire.

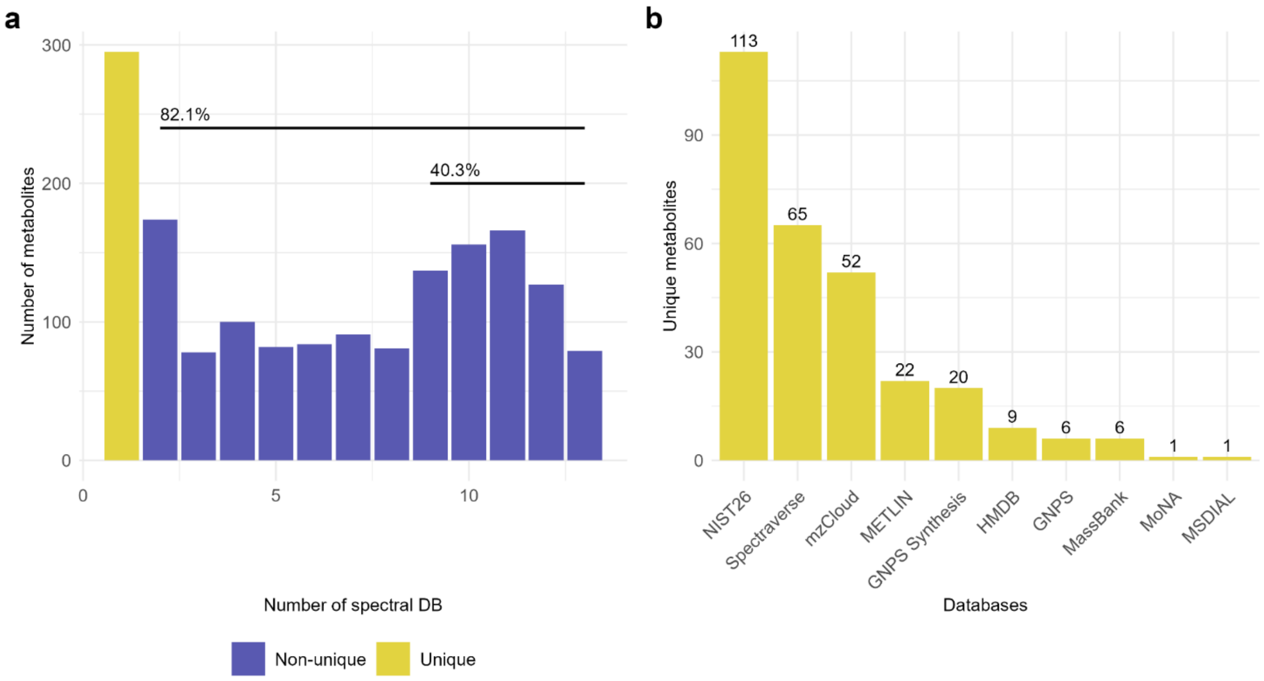


**Supplementary Figure 2. Redundancy and database-specific contributions to the coverage of the *Homo sapiens* genome-scale metabolic reconstruction by ESI-MS/MS spectral databases**. a) Distribution of metabolites according to the number of spectral databases in which they were represented. Only metabolites with an InChIKey matched to at least one spectral database were considered. Yellow bars indicate metabolites found exclusively in one spectral database, whereas purple bars represent metabolites shared by two or more databases. The horizontal lines indicate the cumulative proportions of metabolites represented in at least two databases (82.1%) and at least nine databases (40.3%). b) Number of database-specific metabolites, defined as those found exclusively in a single spectral database, attributed to each spectral resource.

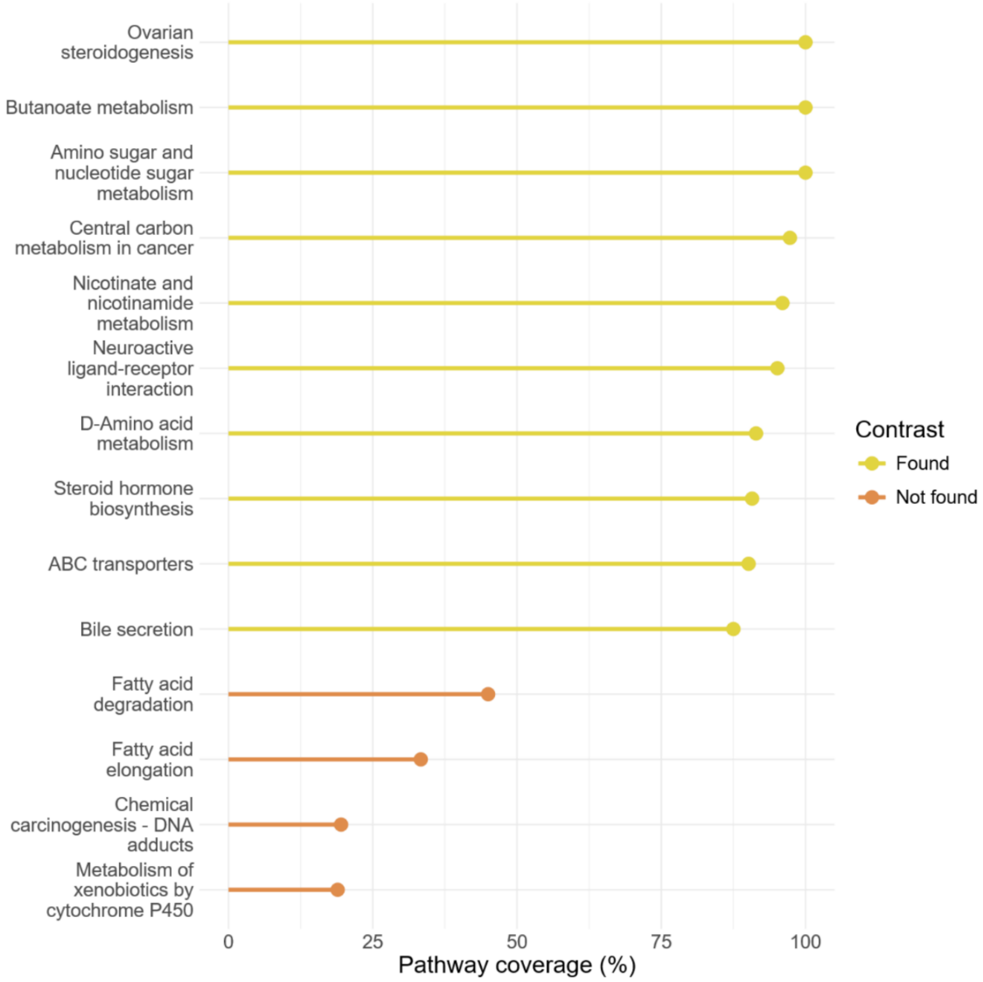


**Supplementary Figure 3.** KEGG pathway overrepresentation analysis (ORA) of the human genome-scale metabolic reconstruction. Pathway enrichment was assessed independently for three metabolite categories defined according to their matching status against the combined MS/MS spectral databases (Global): *Found*, *Not found* and *No InChIKey available*. For each pathway, the proportion of metabolites belonging to the corresponding category is shown relative to all metabolites represented in that pathway within the reconstruction. The ten pathways with the lowest adjusted $p$-values are shown for each category.

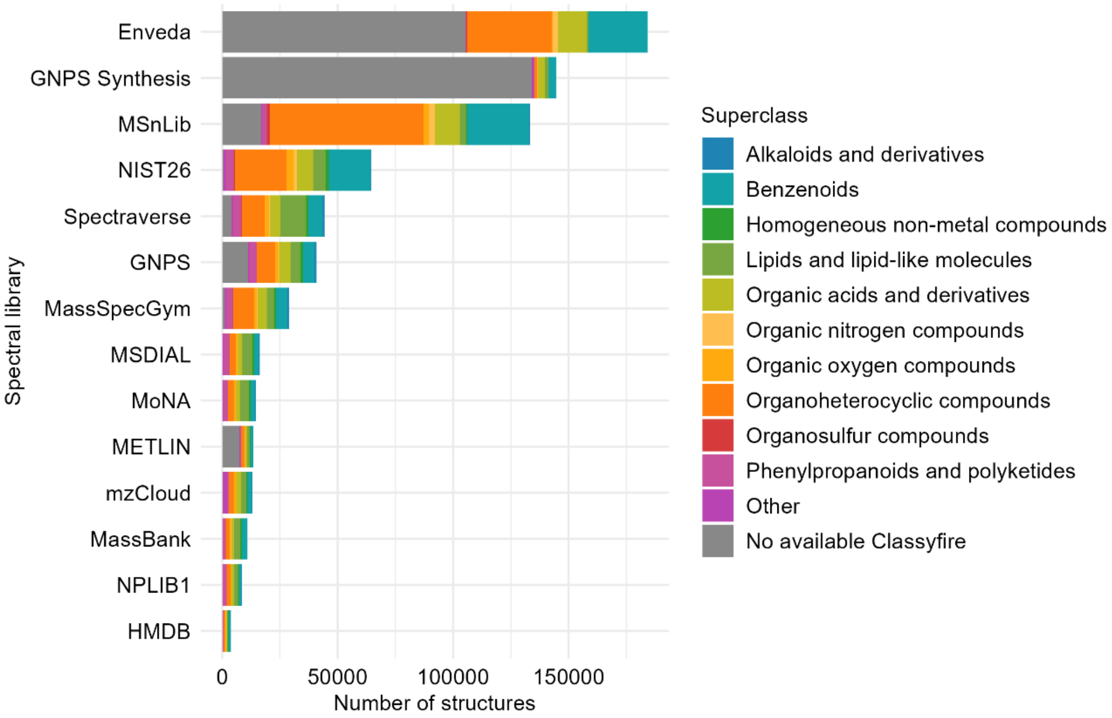


**Supplementary Figure 4: Distribution of ClassyFire superclasses across structures in the spectral databases.** Due to the rate limitations of the ClassyFire web API (approximately 12 requests per minute), we used a precompiled collection of 73.35 million ClassyFire annotations assembled from PubChem, ZINC20 and Enamine REAL (https://zenodo.org/records/20514155). Structures were matched to this reference collection using the first 14 characters of their InChIKeys. Annotation coverage was high for most databases, with the main exceptions being Enveda and GNPS Synthesis, whose novel, combinatorially generated compounds were largely absent from the reference collection, and METLIN, for which di- and tripeptides could not be matched.

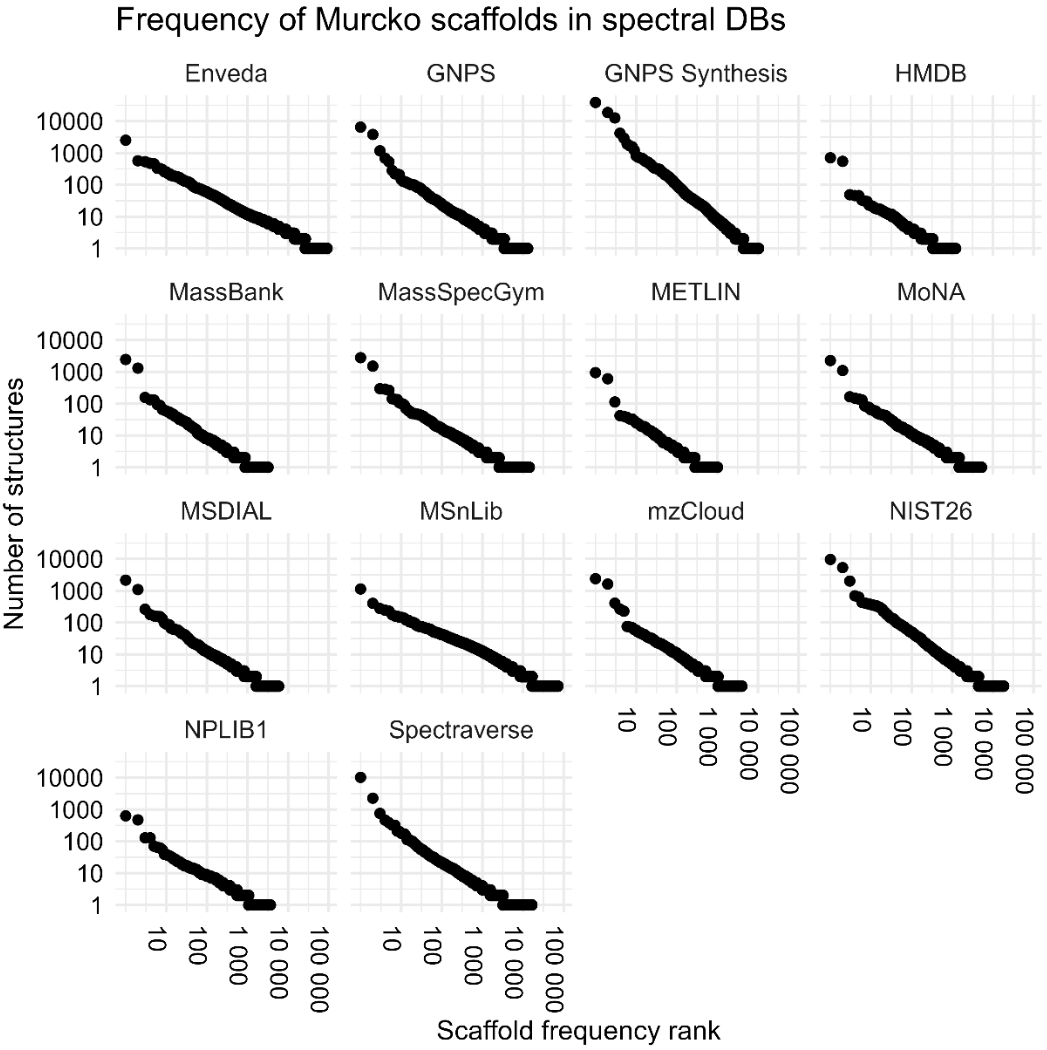


**Supplementary Figure 5. Bemis–Murcko scaffold diversity across individual MS/MS spectral databases.** Rank–frequency distributions of unique Bemis–Murcko scaffolds identified in each spectral database. Each point represents a unique scaffold, with the x-axis indicating its frequency rank (1 = most frequent scaffold) and the y-axis indicating the number of structures containing that scaffold. Both axes are displayed on a $log_{10}$ scale. All spectral databases exhibit distributions consistent with the Zipf–Mandelbrot law, indicating a highly uneven scaffold frequency distribution. This pattern is consistent across databases, regardless of their size or chemical ontology composition.

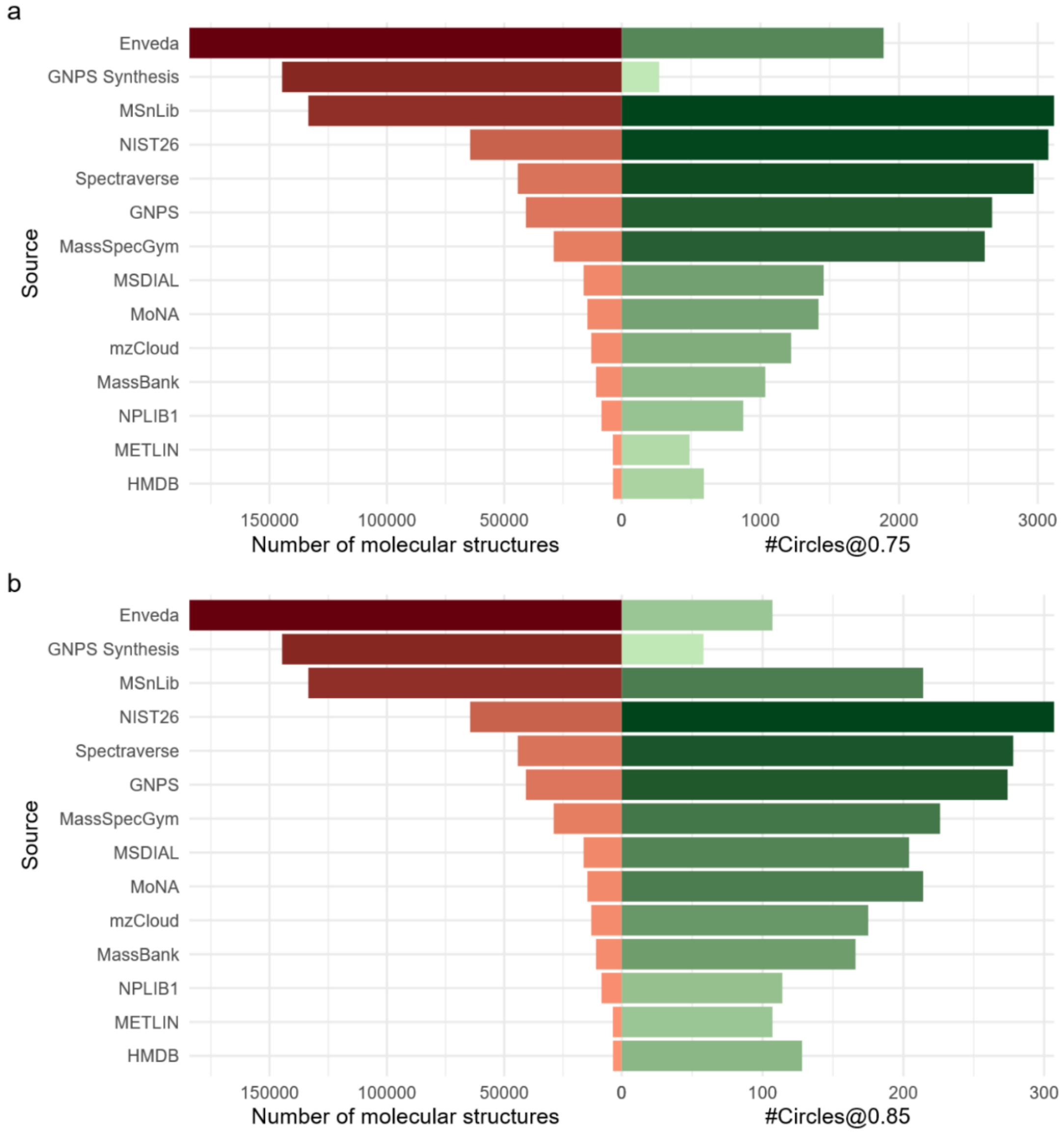


**Supplementary Figure 6: #Circles distributions for thresholds 0.75 and 0.85.** Higher thresholds allow more dissimilar structures to be grouped in each circle, reflecting how many broad compound groups/clusters are present in each database.

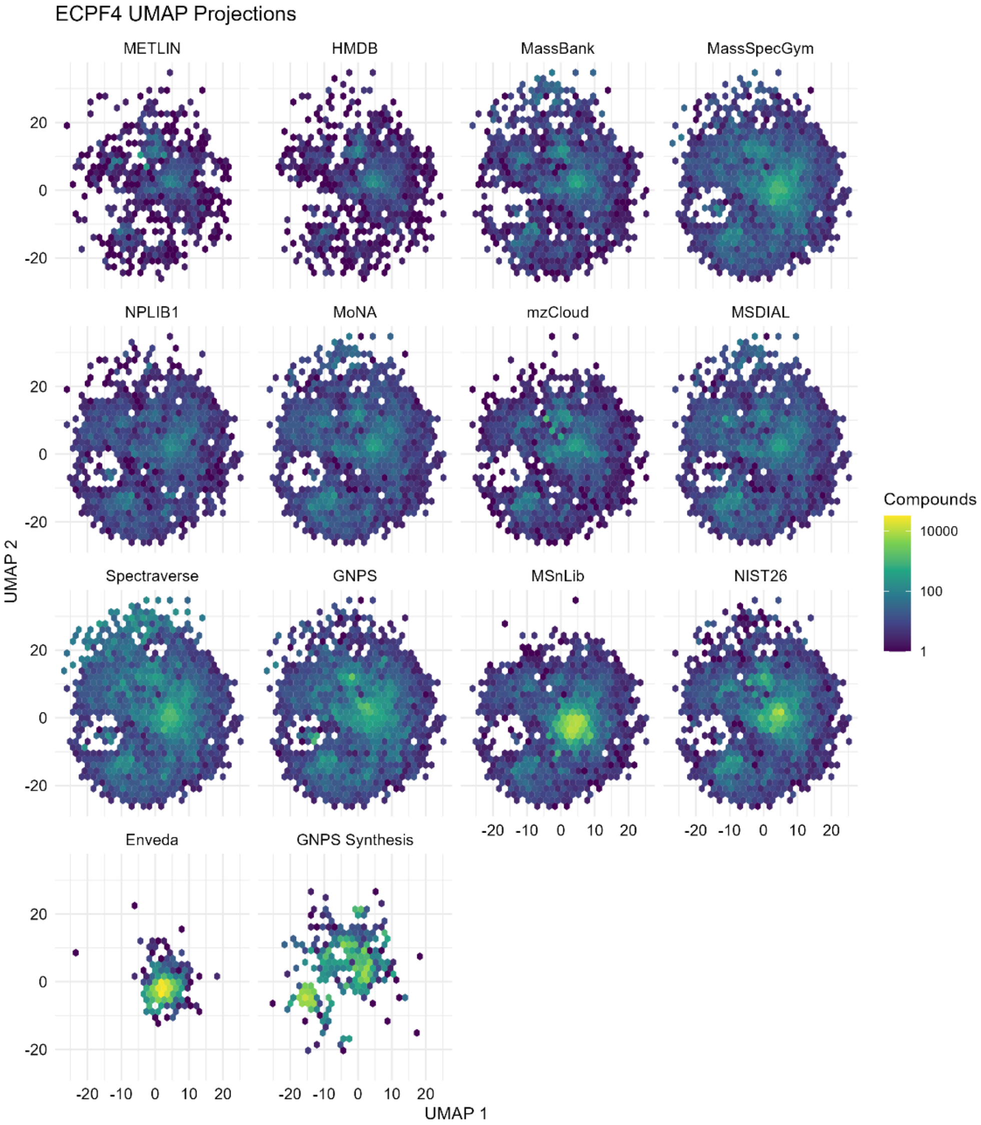


**Supplementary Figure 7. UMAP projections of ECFP4 fingerprints across ESI-MS/MS spectral databases.** Molecular fingerprints were projected into a common two-dimensional space using UMAP with the Tanimoto distance metric. Relative compound density was estimated on a hexagonal grid to highlight regions of chemical space with higher representation.

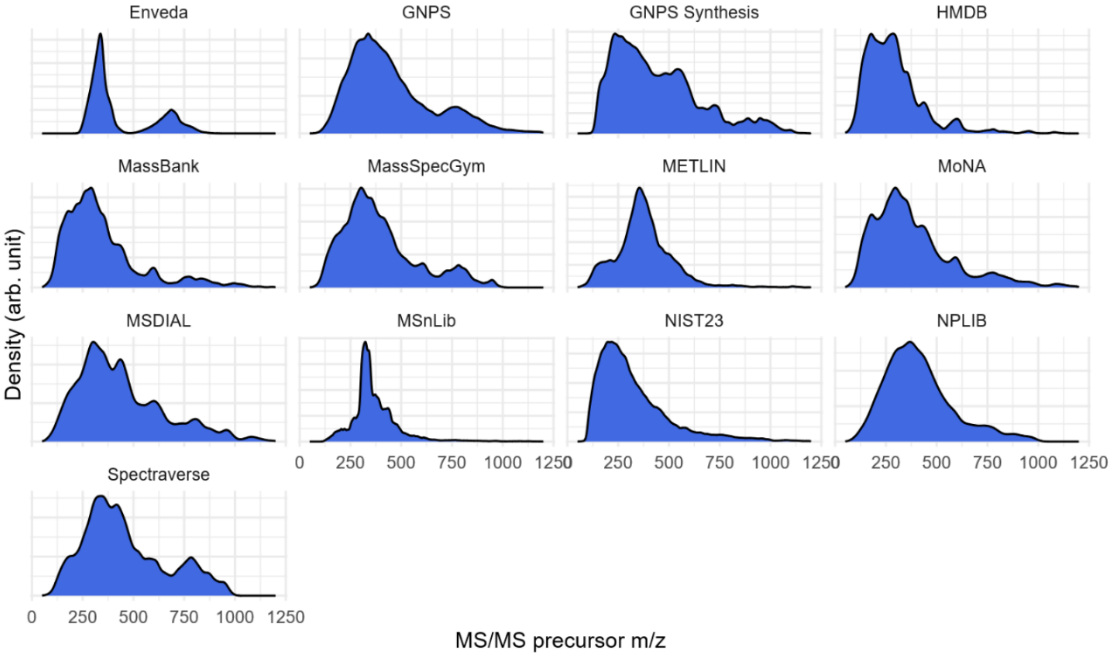



**Supplementary Figure 8. Distribution of precursor ion *m/z* values across ESI-MS/MS spectral databases.** Density plots show the distribution of precursor ion *m/z* values for each of the 13 spectral databases with available precursor-ion metadata. Density is expressed in arbitrary units to facilitate comparison of distribution profiles independently of database size. Most databases exhibit broad, right-skewed distributions, whereas Enveda and MSnLib show comparatively narrow distributions dominated by precursor ions around *m/z* 300–400.
